# IFN-I-induced GITRL on monocyte-lineage cells within the tumor promotes CXCR6 expression on intratumoral CD8 T cells for tumor control

**DOI:** 10.64898/2026.12.19.775250

**Authors:** Tianning Yu, Melanie Girard, Yasmin Anning, Justin Yung, Carolina de Amat Herbozo, Miaoxi Liu, Karen KM Yeung, Tania H. Watts

## Abstract

T cell responses against tumors are typically initiated in tumor-draining lymph nodes (TDLN). However, whether additional locally delivered co-stimulatory signals regulate post-priming CD8^+^ T cell responses within tumors is unclear. The co-stimulatory TNFRSF receptor GITR provides an important survival signal for activated T cells. Here we show that type I interferon (IFN-I) induces GITR ligand (GITRL) expression on monocyte-lineage cells (MC), rather than classical dendritic cells within the tumor, and, using conditional deletion of *Gitrl* in *Ccr2+* or *Zbtb46+* cells, we show that GITRL on MC is required for tumor control. GITR signaling intrinsically induced CXCR6 expression on CD8^+^ T cells preferentially within tumors compared to the tumor draining lymph node and increased the intratumoral accumulation of CD8 effector and CD69^+^CD103^+/-^ tissue-resident memory-like T cells. Consistently, disruption of the CXCR6-CXCL16 axis impaired tumor control. GITR signaling also increased protein synthesis in activated CD8^+^ T cells. These findings identify a tumor-localized IFN-I-licensed MC-GITRL-GITR-CXCR6 axis that provides a post-priming co-stimulatory signal to CD8^+^ T cells within tumors to promote T cell accumulation and tumor control.

## Main

Effective antitumor immunity requires not only CD8^+^ T cell priming in lymphoid organs, but also the accumulation, sustained function, and persistence of T cells upon tumor entry. However, inhibitory signals encountered within the tumor microenvironment (TME), including immunosuppressive cytokines and inhibitory receptor-ligand interactions, can profoundly limit T cell responses ^1, 2, 3^.Therapeutic blockade of inhibitory receptors such as PD-1/PD-L1 is thought to act predominantly on precursors of exhausted T cells within tumor draining lymph nodes (TDLN) ^4, 5^. Similarly, co-stimulatory signals are classically considered to take place in the draining LN during initial T cell priming ^6, 7^. However, the question remains whether activated CD8^+^ T cells continue to require co-stimulatory signals after they reach peripheral tumor tissue. Because the TME imposes metabolic, inflammatory and spatial constraints on infiltrating T cells, locally delivered co-stimulation could provide an additional checkpoint regulating their accumulation and persistence ^2, 8, 9^.

Members of the TNFR superfamily are well positioned to provide post-priming signals because they are induced after T cell activation to promote T cell survival ^10^. Here we focus on the costimulatory TNFR family member GITR (TNFRSF18). Previous work showed that during infection with lymphocytic choriomeningitis virus clone 13, GITR provides costimulatory signals to promote T cell accumulation with delayed kinetics compared to TCR signaling ^11^. In viral infection models, GITR ligand (GITRL) expression is dependent on type I interferon (IFN-I) and found predominantly on inflammatory monocyte lineage cells (MC), rather than on classical dendritic cells (cDC) ^11, 12^.

In contrast to the scenario of infection, relatively little is known about co-stimulation within the TME. Within the TME, recruited MC can acquire tumor-promoting macrophage or suppressive myeloid states that impair antitumor immunity ^13, 14^. Conversely, during infection or inflammation, MC enter the inflamed tissue and differentiate into monocyte-derived dendritic cells and macrophages that aid in pathogen control ^15^. Recent data show that induction of a strong local IFN-I response, through focal radiation treatment or delivery of STING agonists to the tumor, activates an inflammatory program in MC, as well as a reduction in the TGF-β/proangiogenic signature, thereby contributing to tumor elimination ^16, 17, 18^. However, the exact mechanisms by which MC contribute to tumor control in the context of a strong IFN-I signal remain incompletely defined.

Here we investigated whether a local co-stimulatory signal, delivered by tumor-resident MC, is required within the TME for post-priming CD8^+^ T cell responses. As proof of principle, we used STING agonists delivered intratumorally to induce a strong local IFN-I signal. We show that cell-intrinsic IFN-I signaling preferentially induces GITRL on inflammatory MC rather than on cDC within tumors, with minimal expression in the TDLN. Deletion of GITRL in CCR2^+^, but not Zbtb46^+^, cells impaired melanoma control, implicating GITRL on MC. Using mixed bone marrow chimeras and spectral flow cytometry, we found that one of the most striking effects of T cell intrinsic GITR-signaling was the tumor localized induction of CXCR6, a chemokine receptor associated with T cell positioning or retention in tissues^19, 20, 21, 22, 23^. Consistently, GITR expression was associated with T cell accumulation within the tumors and blocking the CXCR6-CXCL16 axis impaired tumor control. GITR signaling also increased protein biosynthesis and increased the accumulation of CD69^+^CD103^+^ and CD69^+^ CD103^-^ tissue-resident memory (T_RM_)-like cells following tumor clearance. These data support the hypothesis that a local co-stimulatory signal is required within the TME for optimal post-priming CD8^+^ T cell responses.

## Results

### Cell-intrinsic IFN-I signaling induces GITRL on MC within the tumor

To assess the potential role of GITRL in co-stimulation of anti-tumor immunity, we first investigated GITRL expression on APC in B16F10.OVA tumors and TDLN following intratumoral treatment with the STING agonist ADU-S100 ^18^ or with vehicle control (**Fig. 1A**). STING agonist treatment was initiated on days 10-12 post-tumor inoculation. By days 1 through 3 post-treatment GITRL was significantly elevated on Ly6C^hi^ inflammatory MC from treated mice relative to vehicle controls, with peak expression at day 3, returning toward baseline by day 5. In contrast, GITRL expression remained low in the TDLN and did not differ significantly between ADU-S100- and vehicle-treated mice at any time point (**Fig. 1B**). To determine whether GITRL induction was driven by cell-intrinsic IFN-I signaling, we generated *Ifnar1^+/+^*: *Ifnar1^-/-^* mixed bone marrow chimeras and harvested tumors 2 days after treatment (**Fig. 1C**). GITRL expression was significantly increased on *Ifnar1*^+/+^ Ly6C^hi^ MC compared to their *Ifnar1*^-/-^ counterparts within the same mice, indicating that ADU-S100-induced GITRL expression is predominantly dependent on cell-intrinsic IFNAR signaling (**Fig. 1D-E; gating strategy shown in Extended Data Fig. 1A)**. In contrast, we did not detect significant induction of GITRL on cDC1 or cDC2 **(Extended Data Fig. 1B-C).** Together, these data indicate that IFN-I selectively induces GITRL expression on tumor-localized MC.

**Fig. 1:**
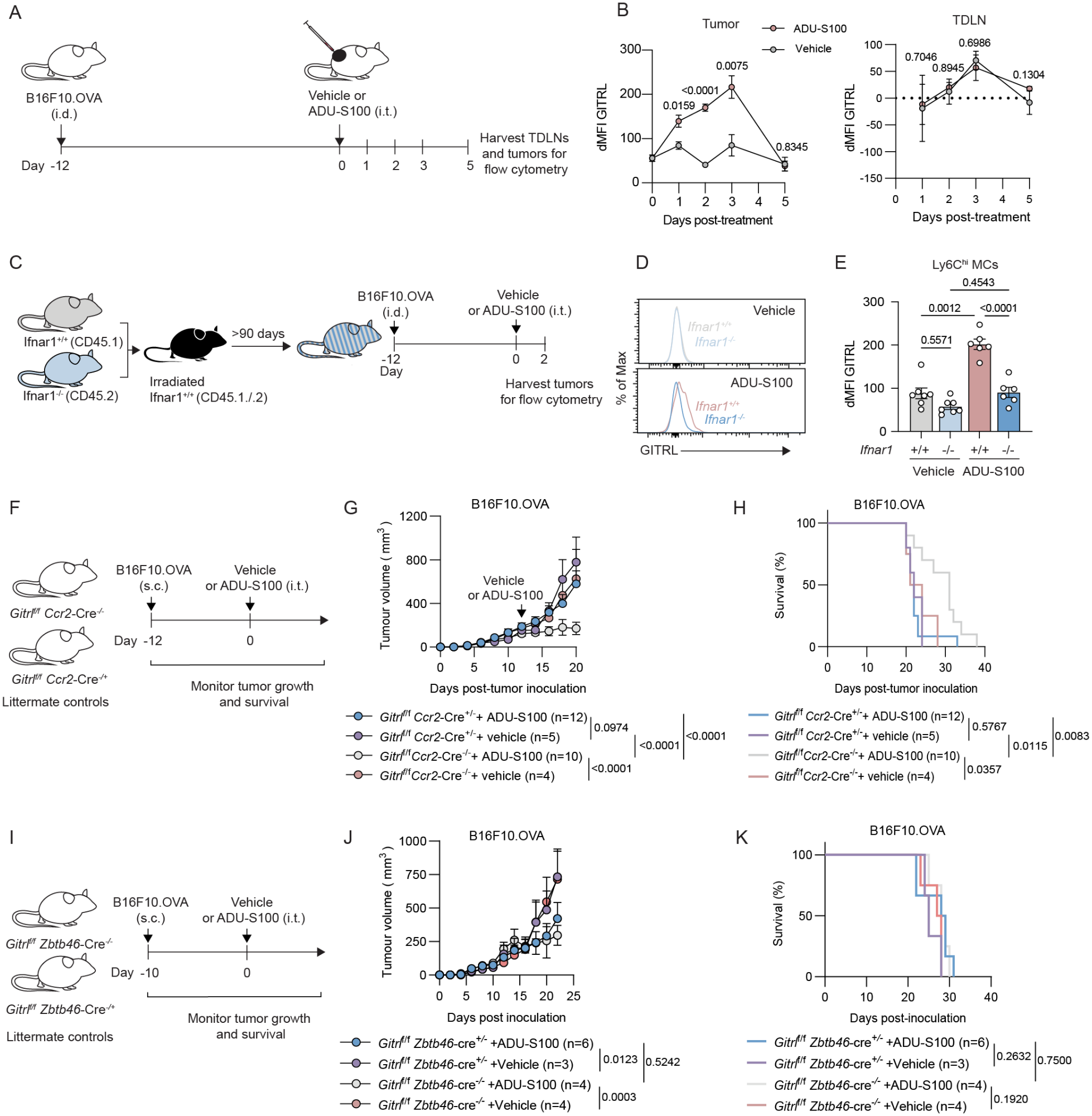
Type I interferon induces tumor-localized GITRL on MC for optimal tumor control. **A**, Experimental workflow for panel (B). C57BL/6 mice were inoculated intradermally with B16F10.OVA cells. On day 12, mice were given a single intratumoral injection of ADU-S100 or vehicle control. TDLN and tumors were harvested at the indicated times for flow cytometric analysis. **B,** GITRL expression, shown as difference in mean fluorescence intensity (ΔMFI), on Ly6C^hi^ MC in the tumors and TDLN of mice treated with ADU-S100 or vehicle at the indicated time points. For ADU-S100-treated mice, n = 4 at day 0 and n = 6 per time point on days 1-5; for vehicle-treated mice, n = 4 per time point on days 1-5. **C,** Experimental workflow for panels (D, E). *Ifnar1* mixed bone marrow chimeras were inoculated with B16F10.OVA tumors and treated with ADU-S100 or vehicle 12 days later. Tumors were harvested 2 days later. **D, E,** Representative histogram (D) and quantification of GITRL ΔMFI (E) on paired *Ifnar1^+/+^* and *Ifnar1^-/-^* Ly6C^hi^ MC on day 2 after ADU-S100 (n = 6) or vehicle (n = 7) treatment. **F,** Experimental workflow for panels (G, H). *Gitrl^fl/fl^* and *Gitrl^fl/fl^ Ccr2-Cre* mice were inoculated with B16F10.OVA tumors and treated with ADU-S100 or vehicle 12 days later. **G, H,** Tumor growth (G) and survival (H) of B16F10.OVA tumor-bearing *Gitrl^fl/fl^* and *Gitrl^fl/fl^ Ccr2-Cre* littermate mice. **I,** Experimental workflow for panels (J, K). *Gitrl^fl/fl^* and *Gitrl^fl/fl^ Zbtb46-Cre* mice were inoculated with B16F10.OVA tumors and treated with ADU-S100 or vehicle 10 days later. **J, K,** Tumor growth (J) and survival (K) of B16F10.OVA tumor-bearing *Gitrl^fl/fl^* and *Gitrl^fl/fl^ Zbtb46-Cre* littermate mice. ΔMFI values in panels (B, D, E), were calculated after subtraction of the corresponding fluorescence-minus-one (FMO) control. Statistical significance was assessed using unpaired t-tests (B), three-way repeated-measures ANOVA with Tukey’s multiple-comparisons test (E), two-way repeated-measures ANOVA with Tukey’s multiple-comparisons test (G, J), or log-rank (Mantel-Cox) test (H, K). Data are pooled from at least two independent experiments. Error bars represent mean ± s.e.m. *P* values are indicated in the figure. Sample sizes for G, H, J, K are indicated in the figure.

### IFN-I-induced GITRL on MC is required for tumor control

To determine the contribution of GITRL on MC to tumor control, we deleted *Gitrl* in CCR2-expressing cells by crossing *Ccr2*-Cre mice to *Gitrl^fl/fl^* mice **(Extended Data Fig. 1D).** Cre-mediated deletion of *Gitrl* was confirmed by PCR in FACS-sorted MC from *Gitrl*^fl/fl^ *Ccr2*-Cre^-/+^ mice **(Extended Data Fig. 1E).** We then assessed tumor growth and survival in *Gitrl*^fl/fl^ *Ccr2*-Cre mice and littermate controls (**Fig. 1F**). Loss of GITRL in CCR2-lineage cells impaired ADU-S100-mediated control of B16F10.OVA tumors, resulting in accelerated tumor growth and reduced mouse survival (**Fig. 1G-H**). A similar impairment in tumor control upon GITRL deletion was observed in the YUMM1.7.OVA melanoma model ^24^ following ADU-S100 treatment **(Extended Data Fig. 1F-H).** Moreover, loss of GITRL on CCR2+ cells also impaired YUMM1.7.OVA tumor control following treatment with the structurally distinct STING agonist MSA-2 **(Extended Data Fig. 1I-K)** ^25^. Because CCR2 can also be expressed by some dendritic cells, we generated *Gitrl*^fl/fl^ *Zbtb46*-Cre mice, as Zbtb46 is expressed on all cDC, including DC1, 2 and 3 but not on MC ^26, 27^ (**Fig. 1I**). In contrast to *Ccr2*-Cre-mediated deletion, *Zbtb46*-Cre-mediated deletion of *Gitrl* did not significantly alter ADU-S100-mediated control of tumor growth or mouse survival (**Fig. 1J-K**). Together, these data indicate that GITRL on MC, rather than on cDC, is required for optimal tumor control during STING agonist treatment.

### GITR signaling intrinsically promotes the intratumoral accumulation of CD8^+^ T cells

To test whether intrinsic GITR signaling directly impacted T cell accumulation in tumor bearing mice, we generated *Gitr^+/+^*: *Gitr^-/-^* mixed bone marrow chimeras in which approximately half the hematopoietic compartment lacked *Gitr* (**Fig. 2A**). Donor *Gitr^+/+^* and *Gitr^-/-^* CD4^+^ and CD8^+^ T cells were distinguished by congenic markers **(for gating strategy see Extended Data Fig. 2A).** This model allows the comparison of *Gitr^+/+^* and *Gitr^-/-^* T cells in the same environment and allows one to deduce direct T cell intrinsic effects of GITR. Prior to tumor inoculation, peripheral blood contained comparable proportions of *Gitr^+/+^* and *Gitr^-/-^* CD4^+^ and CD8^+^ T cells (**Fig. 2B**). Three days after vehicle treatment, the relative proportions of *Gitr^+/+^* to *Gitr^-/-^* CD4^+^ and CD8^+^ T cells remained similar to their pre-inoculation ratios (**Fig. 2C-J**). In contrast, following ADU-S100 treatment, *Gitr*^+/+^ cells comprised on average 82.6%, 98.5%, and 91.6% of total intratumoral CD8^+^ T cells on days 3, 5, and 8, respectively (**Fig. 2C-D**). A similarly strong competitive advantage was observed among intratumoral OVA-specific CD8^+^ T cells, of which *Gitr*^+/+^ cells comprised 83.5%, 92.2%, and 87.7% at the corresponding time points (**Fig. 2E-F**). The GITR-dependent advantage in OVA-specific CD8^+^ T cell accumulation was also observed in the TDLN but with a less substantial effect than in the tumor (**Fig. 2G-H**). GITR also affected total CD4^+^ T cell accumulation within tumors at later time points, but this effect was delayed and smaller than that observed for CD8^+^ T cells (**Fig. 2I-J**). Consistent with the more pronounced intratumoral effect, the competitive advantage of *Gitr*^+/+^ total CD8^+^ T cells in the TDLN was not evident at early time points but emerged by day 8, whereas no comparable GITR-dependent advantage was observed among total LN CD4^+^ T cells **(Extended Data Fig. 2B-E).**

**Fig. 2:**
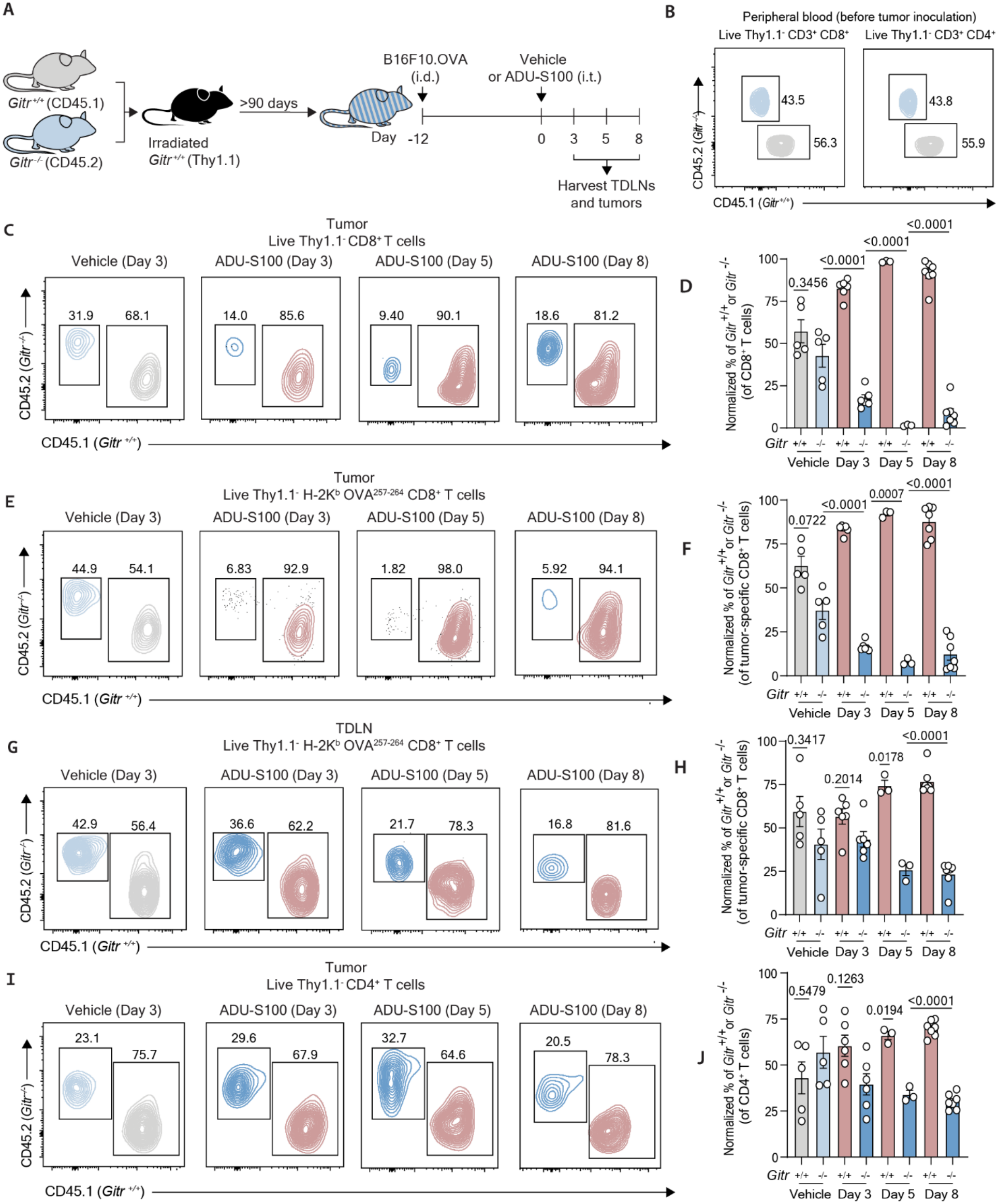
T cell-intrinsic GITR signaling promotes intratumoral CD8 T cell accumulation. **A**, Experimental workflow for *Gitr*^+/+^: *Gitr*^-/-^ mixed bone marrow chimeras inoculated with B16F10.OVA tumors and treated with ADU-S100 or vehicle 12 days later. Tumors and TDLN were harvested 3 days after ADU-S100 (n = 6) and vehicle (n = 5) treatment, 5 days after ADU-S100 (n = 3) treatment and 8 days after ADU-S100 (n= 7) treatment and *Gitr*^+/+^ and *Gitr*^-/-^ cell proportions were determined based on CD45.1 and CD45.2 staining. **B,** Representative flow plots of Thy1.1^-^CD3^+^CD8^+^ and Thy1.1^-^CD3^+^CD4^+^ *Gitr*^+/+^ and *Gitr*^-/-^ T cells prior to tumor inoculation in blood. **C, D,** Representative flow plots (C) and quantification of normalized frequency (D) of tumor-infiltrating *Gitr*^+/+^ and *Gitr*^-/-^ Thy1.1^-^CD3^+^CD8^+^ T cells. **E, F,** Representative flow plots (E) and quantification of normalized frequency (F) of *Gitr*^+/+^ and *Gitr*^-/-^ tumor-infiltrating H-2K^b^ OVA_257-264_-specific Thy1.1^-^CD3^+^CD8^+^ T cells. **G, H,** Representative flow plots (G) and quantification of normalized frequency (H) of *Gitr*^+/+^ and *Gitr*^-/-^ TDLN H-2K^b^ OVA_257-264_-specific Thy1.1^-^CD3^+^CD8^+^ T cells. **I, J,** Representative flow plots (I) and quantification of normalized frequency (J) of tumor-infiltrating *Gitr*^+/+^ and *Gitr*^-/-^ Thy1.1^-^CD3^+^CD4^+^ T cells. For data in panels D, F, H, J, the frequencies of *Gitr*^+/+^ and *Gitr*^-/-^ cells were normalized to the pre-inoculation frequencies of *Gitr*^+/+^ and *Gitr*^-/-^ cells in peripheral blood within each mouse. Statistical significance was assessed using one-sample t-test (D, F, H, J) to compare the normalized frequency of *Gitr*^+/+^ cells to a hypothetical value of 50 that corresponds to no competitive advantage. Data are pooled from at least two independent experiments. Error bars represent mean ± s.e.m. *P* values are indicated in the figure.

ADU-S100 also increased the proportion of cytokine (IFNγ, TNF, IL-2) -producing CD44^hi^ CD8⁺ T cells in tumors in both genotypes, with a modest but significantly higher frequency of cytokine+ cells among *Gitr*^+/+^ than *Gitr*^-/-^ cells. In contrast, no genotype-dependent differences in the frequency of cytokine-producing CD8⁺ T cells were detected in TDLN (**Extended Data Fig. 2F-G**).

Together, these data demonstrate that T cell-intrinsic GITR signaling promotes tumor-specific CD8⁺ T cell accumulation within tumors, with more limited effects in the TDLN and on CD4⁺ T cells.

### GITR signaling selectively induces CXCR6 expression on intratumoral CD8^+^ T cells

To further investigate how T cell-intrinsic GITR signaling shapes the intratumoral CD8^+^ T cell phenotype, we performed spectral flow cytometric analysis of tumors and TDLN from *Gitr^+/+^*: *Gitr^-/-^* mixed bone marrow chimeras on day 3 post-treatment (**Fig. 3A**). Unsupervised clustering of tumor-infiltrating live Thy1.1^-^ CD3^+^ CD44^+^ CD62L^-^ CD8^+^ T cells identified five phenotypic clusters (**Fig. 3B**) Both ADU-S100 treatment and GITR expression profoundly influenced T cell frequencies within clusters, with cluster 2 and 3 substantially impacted by GITR signaling in the ADU-S100-treated samples (**Fig. 3C**). Cluster 2 displayed relatively high expression of Ki-67, CD25, PD-1, KLRG1, TCF-1, CD127, CXCR6, CD69 and CD103 (**Fig. 3D**). Comparisons across genotype, treatment and tissue revealed a broader GITR-dependent phenotypic shift in tumors than in TDLN following ADU-S100 treatment (**Fig. 3E**). In tumors, *Gitr*^+/+^ CD8^+^ T cells showed increases in CXCR6, CD25, PD-1, CD69, KLRG1 and CX3CR1 expression, relative to their *Gitr*^-/-^ counterparts, consistent with GITR allowing the persistence of cells with an activated effector and tissue resident phenotype (**Fig. 3E and Extended Data Fig. 3A–K).** Together, these data indicate that GITR signaling reshapes multiple aspects of the activation, differentiation, and tissue-associated phenotype of CD8^+^ T cells.

**Fig. 3:**
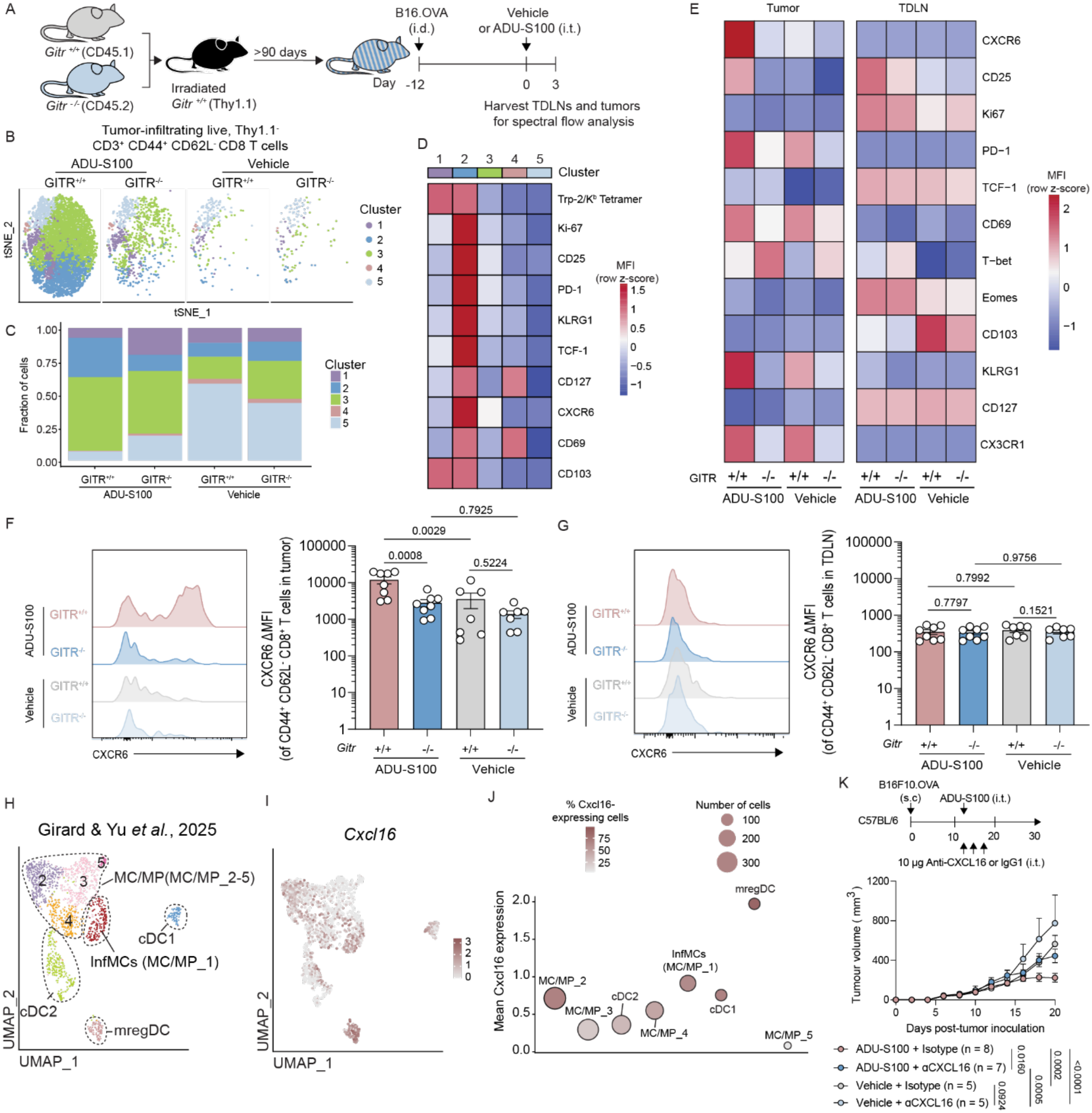
T cell-intrinsic GITR signaling induces CXCR6 expression on intratumoral CD8 T cells. **A**, Experimental workflow for panels B-G. *Gitr*^+/+^: *Gitr*^-/-^ mixed bone marrow chimeras were inoculated with B16F10.OVA tumors and treated with ADU-S100 or vehicle 12 days later. Tumors and TDLN were harvested 3 days after ADU-S100 (n = 8) or vehicle (n = 7) treatment for spectral flow cytometric analysis. **B,** t-SNE projection of *Gitr*^+/+^ and *Gitr*^-/-^ Thy1.1^-^ CD3^+^ CD44^+^ CD62L^-^CD8^+^ T cells. **C,** Relative abundance of each cluster among *Gitr*^+/+^ and *Gitr*^-/-^ Thy1.1^-^ CD3^+^ CD44^+^ CD62L^-^CD8 T cells in tumors. **D,** Heatmap showing row-wise z-scored MFI of the indicated markers across FlowSOM clusters in tumors. **E,** Heatmap showing row-wise z-scored MFI of the indicated markers across genotypes and treatments in tumors and TDLN. **F.** Representative histograms of CXCR6 expression and quantification of CXCR6 ΔMFI on *Gitr*^+/+^ and *Gitr*^-/-^Thy1.1^-^CD3^+^ CD44^+^ CD62L^-^CD8^+^ T cells in tumors. **G,** Representative histograms of CXCR6 expression and quantification of CXCR6 ΔMFI on *Gitr*^+/+^ and *Gitr*^-/-^Thy1.1^-^CD3^+^ CD44^+^ CD62L^-^CD8^+^ T cells in TDLN. **H-J,** UMAP display (H), feature plot of *Cxcl16* (I) and J, Bubble plot showing *Cxcl16* expression and number of cells per cluster (J) from scRNA-seq analysis of myeloid cells isolated from tumors of *Ifnar1* mixed bone marrow chimeric mice on day 2 post-treatment with ADU-S100 or vehicle. J, Bubble plot showing *Cxcl16* expression and number of cells per cluster. Data were reproduced using processed scRNA-seq dataset from GSE297709 ^17^. The original UMAP embedding and cluster annotations were retained from the published analysis. K, Tumor growth in B16F10.OVA-bearing C57BL/6 mice treated with ADU-S100 or vehicle in combination with anti-CXCL16 or IgG1 isotype control. ΔMFI values (F, G) were calculated after subtraction of the corresponding FMO control. Statistical significance was assessed using two-way repeated-measures ANOVA with Šídák’s multiple-comparisons test (F, G) or two-way repeated-measures ANOVA with Tukey’s multiple-comparisons test (I). Data in B-D are representative of one experiment (n=4 for ADU-S100, n=3 for vehicle). Data in E, F, G and I are pooled from at least two independent experiments. Error bars represent mean ± s.e.m. *P* values are indicated in the figure. Sample sizes for I are indicated in the figure.

Among the GITR-dependent changes, CXCR6 showed the most prominent and tumor-selective effects. Comparison of CXCR6 expression as ΔMFI relative to the corresponding FMO control showed that intratumoral *Gitr*^+/+^ CD8^+^ T cells exhibited the highest CXCR6 expression after ADU-S100 treatment, exceeding both their *Gitr*^-/-^ counterparts and vehicle-treated CD8^+^ T cells (**Fig. 3F**). In contrast, CXCR6 in the TDLN was markedly lower and expression levels did not differ significantly by genotype or treatment (**Fig. 3G**).

CXCL16 is the only known chemokine ligand for CXCR6 ^28^. We explored the cellular source of CXCL16 in our model using a previous scRNA-seq dataset that analyzed myeloid cells in the tumor of STING agonist ADU-S100-treated B16F10.OVA bearing mice ^17^. We found that monocytes as well as some DC subsets expressed *Cxcl16* (**Figure 3H-I**). Although the highest expression appeared to be on a minor subset of regulatory DC, MC were the most abundant cell subset expressing *Cxcl16* (**Fig. 3J**).

To confirm that CXCR6-CXCL16 interaction contributes to tumor control, we treated tumor-bearing mice intratumorally, with a CXCL16-blocking antibody or isotype control in combination with ADU-S100 or vehicle treatment. CXCL16 blockade significantly impaired ADU-S100-mediated tumor control (**Fig. 3K**). Together, these findings identify CXCR6 as a prominent tumor-selective feature of GITR signaling and establishes CXCR6–CXCL16 interaction as a key contributor to STING agonist-mediated tumor control.

### GITR intrinsically drives CXCR6 upregulation in transferred tumor-specific CD8^+^ T cells

To validate GITR-dependent regulation of CXCR6 in a defined tumor-specific CD8^+^ T cell population, we co-transferred equal numbers of activated congenically marked *Gitr*^+/+^ and *Gitr*^-/-^ Pmel-1 CD8^+^ T cells into the same tumor-bearing recipients before ADU-S100 or vehicle treatment (**Fig. 4A–B**). At the time of transfer, *Gitr*^-/-^ Pmel-1 cells exhibited higher CXCR6 expression than their *Gitr*^+/+^ counterparts (**Fig. 4C**). Despite this baseline difference, *Gitr*^+/+^ Pmel-1 cells showed a greater increase in CXCR6 expression relative to the transfer input within ADU-S100-treated tumors, together with a higher frequency of CXCR6^+^ cells compared with *Gitr*^-/-^ cells (**Fig. 4D–E**). In contrast, neither CXCR6 induction relative to input nor the frequency of CXCR6^+^ transferred Pmel-1 cells differed significantly by genotype in the TDLN (**Fig. 4F–G**). These data independently confirm that T cell-intrinsic GITR signaling promotes CXCR6 expression within tumors in a defined tumor-specific CD8^+^ T cell population.

**Fig. 4:**
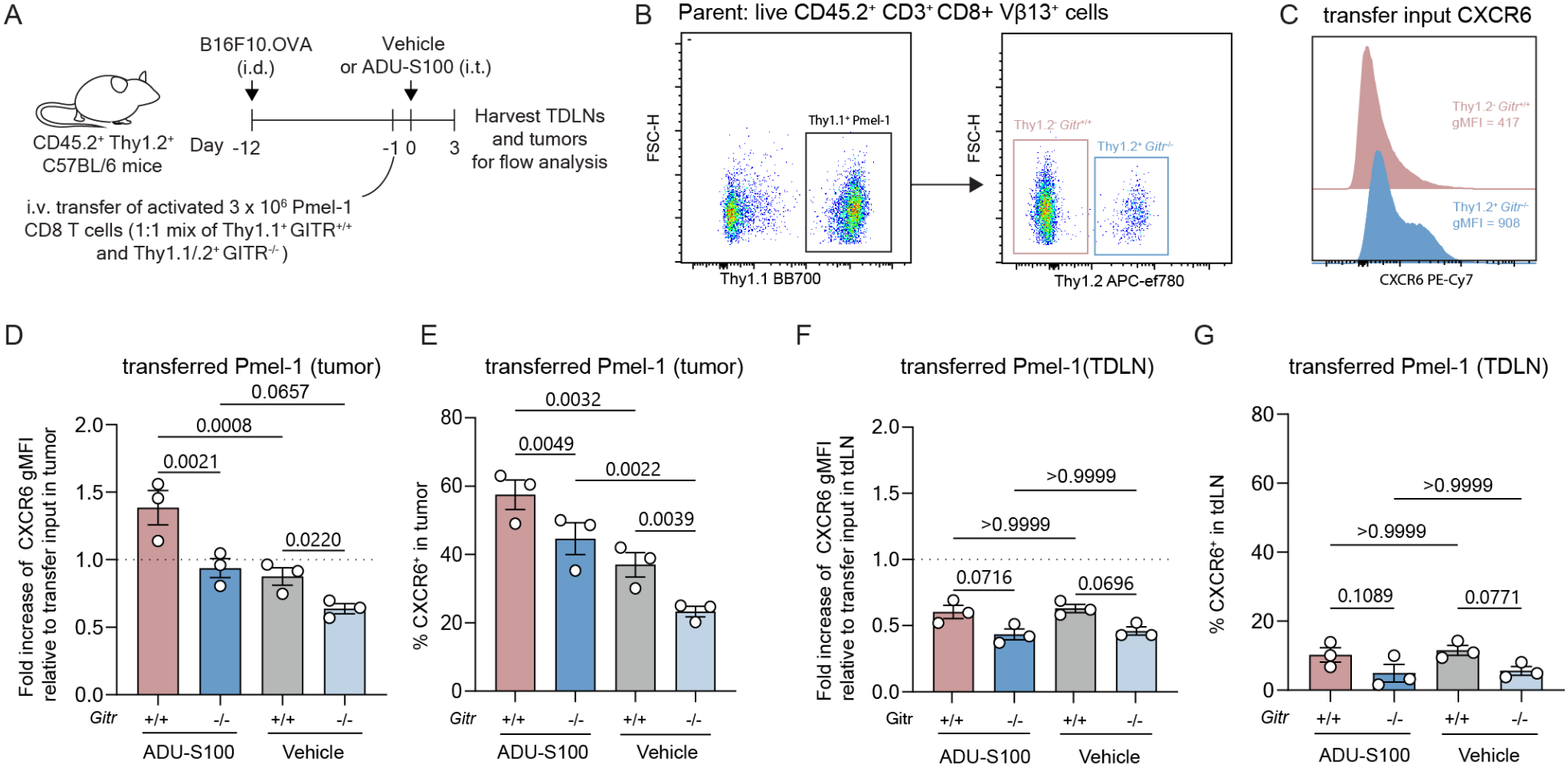
Intrinsic GITR signaling drives CXCR6 upregulation in transferred tumor-specific transgenic CD8^+^ T cells within tumors. **A**, Experimental workflow. C57BL/6 (Thy1.2^+^) mice bearing B16F10.OVA tumors received an intravenous 1:1 mixture of activated *Gitr*^+/+^ (Thy1.1^+^) and *Gitr*^-/-^ (Thy1.1^+^Thy1.2^+^) Pmel-1 CD8^+^ T cells one day before intratumoral treatment with ADU-S100 or vehicle. Tumors and TDLN were harvested 3 days after treatment. B, Representative gating strategy for identification of transferred Pmel-1 CD8^+^ T cells and discrimination of *Gitr*^+/+^ and *Gitr*^-/-^ donor cells. **C,** Representative histogram showing CXCR6 expression on *Gitr*^+/+^ and *Gitr*^-/-^ Pmel-1 cells at the time of transfer. **D, E,** Fold change in CXCR6 geometric mean fluorescence intensity (gMFI) relative to transfer input (D) and frequency of CXCR6^+^ cells (E) among transferred *Gitr*^+/+^ and *Gitr*^-/-^ Pmel-1 cells recovered from tumors following ADU-S100 or vehicle treatment. **F, G,** Fold change in CXCR6 gMFI relative to transfer input (F) and frequency of CXCR6^+^ cells (G) among transferred *Gitr*^+/+^ and *Gitr*^-/-^ Pmel-1 cells recovered from TDLN. Statistical significance was assessed using two-way repeated-measures ANOVA with Šídák’s multiple-comparisons test. Data are representative of two independent experiments. Error bars represent mean ± s.e.m. *P* values are indicated in the figure.

### GITR signaling promotes local T_RM_-like accumulation and sustained CXCR6 expression

Previous studies have shown that melanoma-specific T cells with a tissue-resident memory phenotype can persist in skin after melanoma clearance and mediate durable protection against subsequent melanoma challenge ^29, 30, 31^. To determine whether T cell-intrinsic GITR signaling affects T_RM_-like CD8^+^ T cell accumulation after tumor clearance, we treated B16F10.OVA-bearing *Gitr*^+/+^:*Gitr*^-/-^ mixed bone marrow chimeras with three doses of ADU-S100 to achieve cure and analyzed CD8^+^ T cells 40 days later. Cells were isolated from local skin at the original tumor site, distal contralateral skin, and the TDLN (**Fig. 5A–B; for gating strategy see Extended Data Fig. 4A).** Based on frequency, *Gitr*^+/+^ cells were strongly enriched over *Gitr*^-/-^ cells within the CD69^+^CD103^+^ compartment in both local and distal skin, but not in the TDLN (**Fig. 5C**). Absolute numbers of *Gitr*^+/+^ CD69^+^CD103^+^ cells were also greater than those of *Gitr*^-/-^ cells and were highest in local skin (**Fig. 5D**). GITR also promoted accumulation of CD69^+^CD103^-^ cells in local skin, with increased absolute numbers of *Gitr*^+/+^ cells over *Gitr*^-/-^ cells, whereas this advantage was not evident in distal skin (**Fig. 5E-F**). Within the CD69^+^CD103^+^ population, *Gitr*^+/+^ cells maintained higher CXCR6 and PD-1 expression specifically in local skin, with no genotype-dependent differences in distal skin or the TDLN (**Fig. 5G-H**). TCF-1 expression was substantially lower in skin than in the TDLN but was higher in *Gitr*^+/+^ than *Gitr*^-/-^ CD69^+^CD103^+^ cells in both local and distal skin, suggesting that GITR signaling influences the differentiation state or persistence of long-lived skin T_RM_-like cells (**Fig. 5I**). In contrast, CXCR6, PD-1, and TCF-1 expression within the CD69^+^CD103^-^ population showed no consistent GITR-dependent differences (**Fig. 5J-L**).

**Fig. 5:**
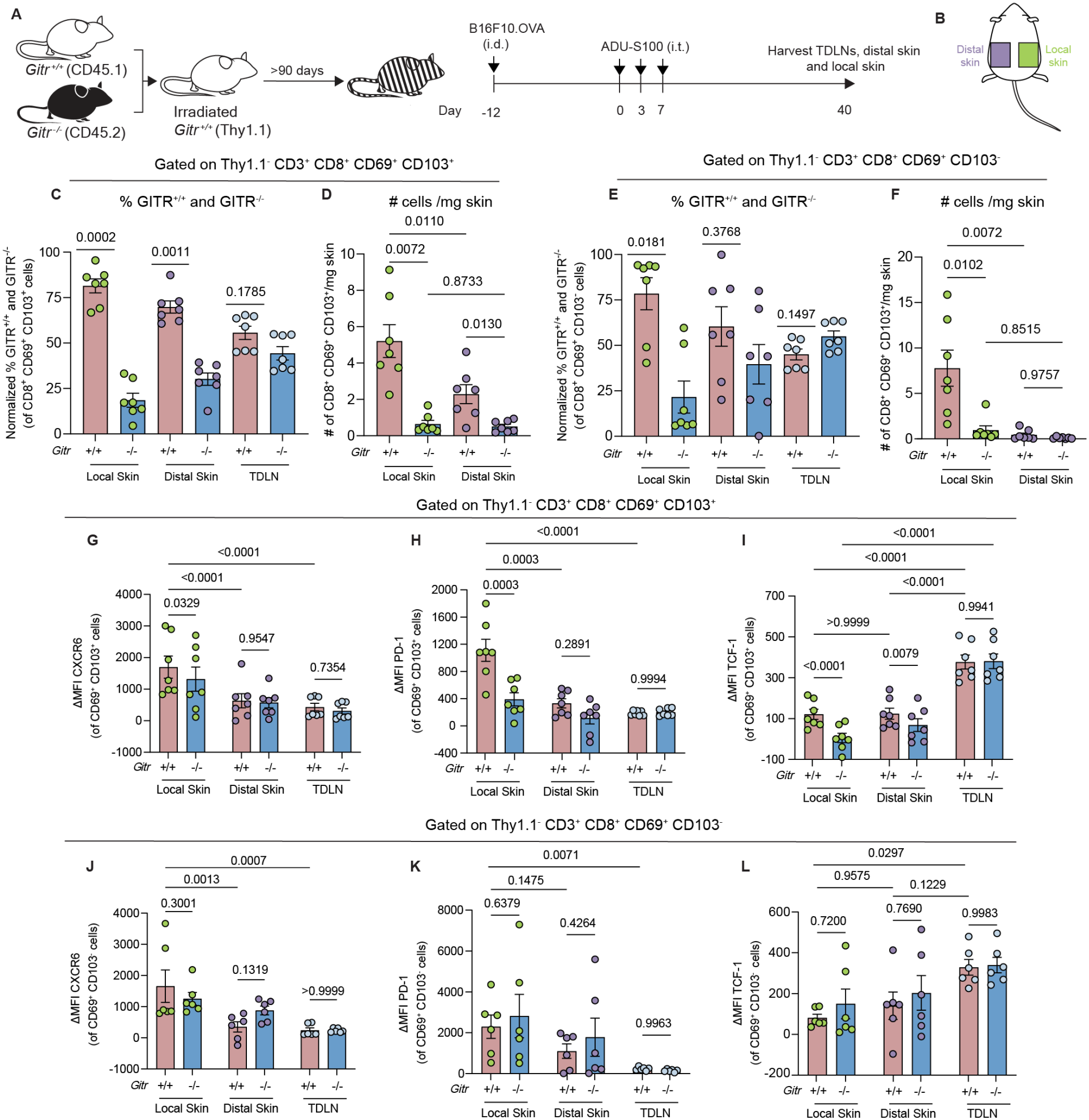
GITR signaling promotes local CD69⁺CD103⁺ tissue-resident memory-like T cell accumulation and CXCR6 expression. **A**, Experimental workflow for *Gitr*^+/+^:*Gitr*^-/-^ mixed bone marrow chimeras inoculated with B16F10.OVA tumors and treated with 3 doses of 10 µg ADU-S100 on days 0, 3 and 7. Local skin, distal skin and TDLN were harvested on day 40 after first treatment (n = 7). **B,** Schematics showing the local skin (green) at the tumor inoculation flank and the distal skin (purple) at the opposite flank. **C, D,** Quantification of normalized frequencies (C), absolute cell number per mg of skin (D) in *Gitr*^+/+^ and *Gitr*^-/-^ CD8^+^ CD69^+^ CD103^+^ subset in different tissues. **E, F**, Quantification of normalized frequencies (E), absolute cell number per mg of skin (F) in *Gitr*^+/+^ and *Gitr*^-/-^ CD8^+^ CD69^+^ CD103^-^ subset in different tissues. **G-I**, ΔMFI of CXCR6 (G), PD-1 (H) and TCF-1 (I) in *Gitr*^+/+^ and *Gitr*^-/-^ CD8^+^ CD69^+^ CD103^+^ subset in different tissues. **J-L**, ΔMFI of CXCR6 (J), PD-1 (K) and TCF-1 (L) in *Gitr*^+/+^ and *Gitr*^-/-^ CD8^+^ CD69^+^ CD103^-^ subset in different tissues. ΔMFI values were calculated after subtraction of the corresponding FMO control. Statistical significance was assessed using one-sample t-test (C, E) to compare the normalized frequency of *Gitr*^+/+^ cells to a hypothetical value of 50 that corresponds to no competitive advantage, or two-way repeated-measures ANOVA with Šídák’s multiple-comparisons test (D, F, G-L). For data in panels J-L, one sample was excluded from the analysis due to absent *Gitr*^-/-^ population. Data are pooled from at least two independent experiments. Error bars represent mean ± s.e.m. *P* values are indicated in the figure.

To further characterize the long-lived T_RM_-like populations, we examined markers associated with activation, differentiation, proliferation, and trafficking **(Extended Data Fig. 4B-G).** Markers including CX3CR1, CXCR3, Eomes, T-bet, Ki-67, and CD25, showed limited or inconsistent GITR-dependent differences by genotype or location. Together, these findings indicate that the durable GITR-dependent advantage in the T_RM_-like compartment is associated with a selective local phenotype, characterized by sustained CXCR6 expression and increased PD-1, rather than broad changes across activation, differentiation, proliferation, or trafficking programs.

### Single-cell transcriptomics links GITR signaling to increased CD8^+^ T cell biosynthetic activity

To characterize the CD8^+^ T cell states associated with GITR-dependent differences in intratumoral accumulation and phenotype, we performed single-cell RNA sequencing of T cells from tumors and TDLN on day 3 after treatment. Single-cell profiling identified distinct CD4^+^ and CD8^+^ states, including T_RM_-like, memory/effector-like, memory/progenitor-like, proliferating, ISG-high, PD-1^+^GZMK^+^ effector-like, and NK-like CD8^+^ populations, together with naïve/T_CM_-like, activated, ISG-high, NF-κB/AP-1-high, and regulatory CD4^+^ populations (**Fig. 6A**). Cluster identities were supported by canonical marker expression and differentially expressed genes (**Fig. 6B; Extended Data Fig. 5A).** The relative abundance of these states differed markedly between tissues, with tumors enriched for differentiated and activated T cell populations compared with TDLN (**Fig. 6C**). Pseudo-bulk transcriptional profiling of CD8^+^ T cells further revealed tissue- and treatment-dependent differences across effector, IFN-I, biosynthetic, proliferative, trafficking, stress, and metabolic programs, with additional variation between *Gitr*^+/+^ and *Gitr*^-/-^ CD8^+^ cells **(Extended Data Fig. 5B**).

**Fig. 6:**
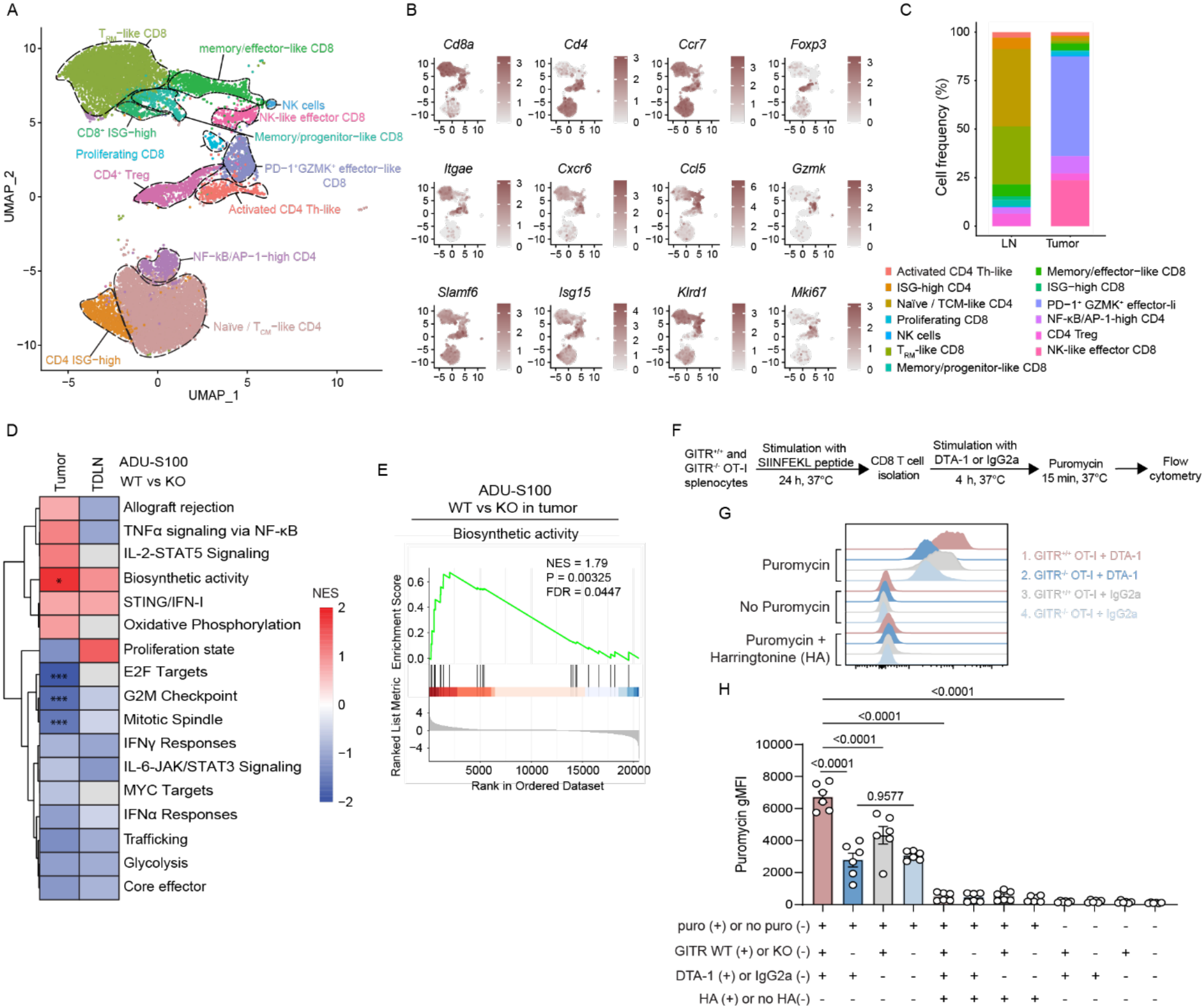
GITR signaling increases protein synthesis in CD8 T cells. **A**, UMAP display of scRNA-seq analysis of Thy1.1^-^ CD45^+^ TCRβ^+^ CD44^+^ T cells from the TDLN and tumors of B16F10.OVA tumor-bearing *Gitr*^+/+^:*Gitr*^-/-^ mixed bone marrow chimeras on day 3 treated with ADU-S100 or vehicle. **B,** Feature plots showing expression of lineage- and state-defining genes across transcriptional clusters. **C,** Relative frequencies of transcriptional clusters in TDLN and tumors. **D,** GSEA comparing *Gitr*^+/+^ and *Gitr*^-/-^ CD8^+^ T cells after ADU-S100 treatment in tumors and TDLN. Positive NES values indicate enrichment in *Gitr*^+/+^ cells and negative NES values indicate enrichment in *Gitr*^-/-^ cells. **E,** GSEA enrichment plot for the RNA/protein biosynthesis gene set in intratumoral ADU-S100-treated *Gitr*^+/+^ versus *Gitr*^-/-^ CD8^+^ T cells. **F,** Experimental workflow for panels **G-H**. **G, H,** Representative histograms (**G**) and quantification of puromycin geometric MFI (gMFI) (**H**) in *Gitr*^+/+^ and *Gitr*^-/-^ CD8^+^ T cells stimulated *in vitro* with DTA-1 or IgG2a isotype control, with puromycin incorporation measured in the presence or absence of harringtonine as indicated. Statistical significance was assessed using one-way ANOVA with Šídák’s multiple-comparisons test (**H**). For GSEA (**D,E**), genes were ranked by average log2 fold change from Wilcoxon rank-sum differential expression analysis, and nominal *P* values from GSEA were adjusted for multiple comparisons using the Benjamini–Hochberg method. Data in **G, H** are pooled from two independent experiments. For **G, H**, each independent experiment used cells pooled from two mice per genotype, with measurements performed in technical triplicate. Error bars represent mean ± s.e.m. *P* values are indicated in the figure. *FDR < 0.05, **FDR < 0.01, ***FDR < 0.001.

To identify transcriptional programs associated with GITR signaling, we performed GSEA of *Gitr*^+/+^ and *Gitr*^-/-^ CD8^+^ T cells. In ADU-S100-treated tumors, GITR^+/+^ cells showed increased transcriptional signals for allograft rejection, IL-2/STAT5 signaling, TNF signaling by NF-κB, and increased biosynthetic activity compared to GITR^-/-^ cells. By contrast, mitotic spindle, G2M checkpoint, E2F targets programs were enriched in *Gitr*^-/-^ CD8^+^ T cells (**Fig. 6D; Extended Data Fig. 5C-E**), indicating that the competitive accumulation of *Gitr*^+/+^ CD8^+^ T cells is not associated with increased cell-cycle transcriptional activities. As the biosynthetic activity gene set was the most strongly enriched in *Gitr*^+/+^ cells (**Fig. 6D-E**), we directly assessed nascent protein synthesis using puromycin incorporation in *Gitr*^+/+^ and *Gitr*^-/-^ OT-I cells ^32^. Following GITR stimulation with the agonistic antibody DTA-1 in vitro, we observed that *Gitr*^+/+^ OT-I cells exhibited greater puromycin incorporation than *Gitr*^-/-^T cells. As expected, the protein translation inhibitor harringtonine markedly suppressed puromycin incorporation (**Fig. 6F-H**). Together, these findings show that T cell-intrinsic GITR signaling promotes biosynthetic activity characterized by increased protein synthesis.

### *TNFRSF18* and *CXCR6* expression mark favorable immune states and survival in human melanoma and other cancers

To investigate whether the GITR-CXCR6-associated phenotype identified in mice was potentially relevant to human tumors, we analyzed gene expression and overall survival in the Cancer Genome Atlas (TCGA) for skin cutaneous melanoma (TCGA-SKCM) ^33^. High expression of either *TNFRSF18* or *CXCR6* was associated with improved overall survival, and a combined *TNFRSF18*+*CXCR6* expression score was likewise associated with improved overall survival (**Fig. 7A-C**). A monocyte-related gene signature was also associated with improved overall survival (**Fig. 7D),** consistent with the relationship between MC and GITR signaling observed in our mouse models. We next examined the immune context associated with *TNFRSF18+CXCR6* expression. The combined score correlated positively with an IFN-I/ISG signature (Spearman ρ = 0.59) and was strongly associated with a cytotoxic lymphocyte signature, with signatures defined in the methods (Spearman ρ = 0.92) (**Fig. 7E-F**). These findings indicate that high *TNFRSF18* and *CXCR6* expression characterizes an IFN-rich, cytotoxic lymphocyte-infiltrated melanoma microenvironment, consistent with the immune state associated with GITR-dependent tumor control in mice.

**Fig. 7:**
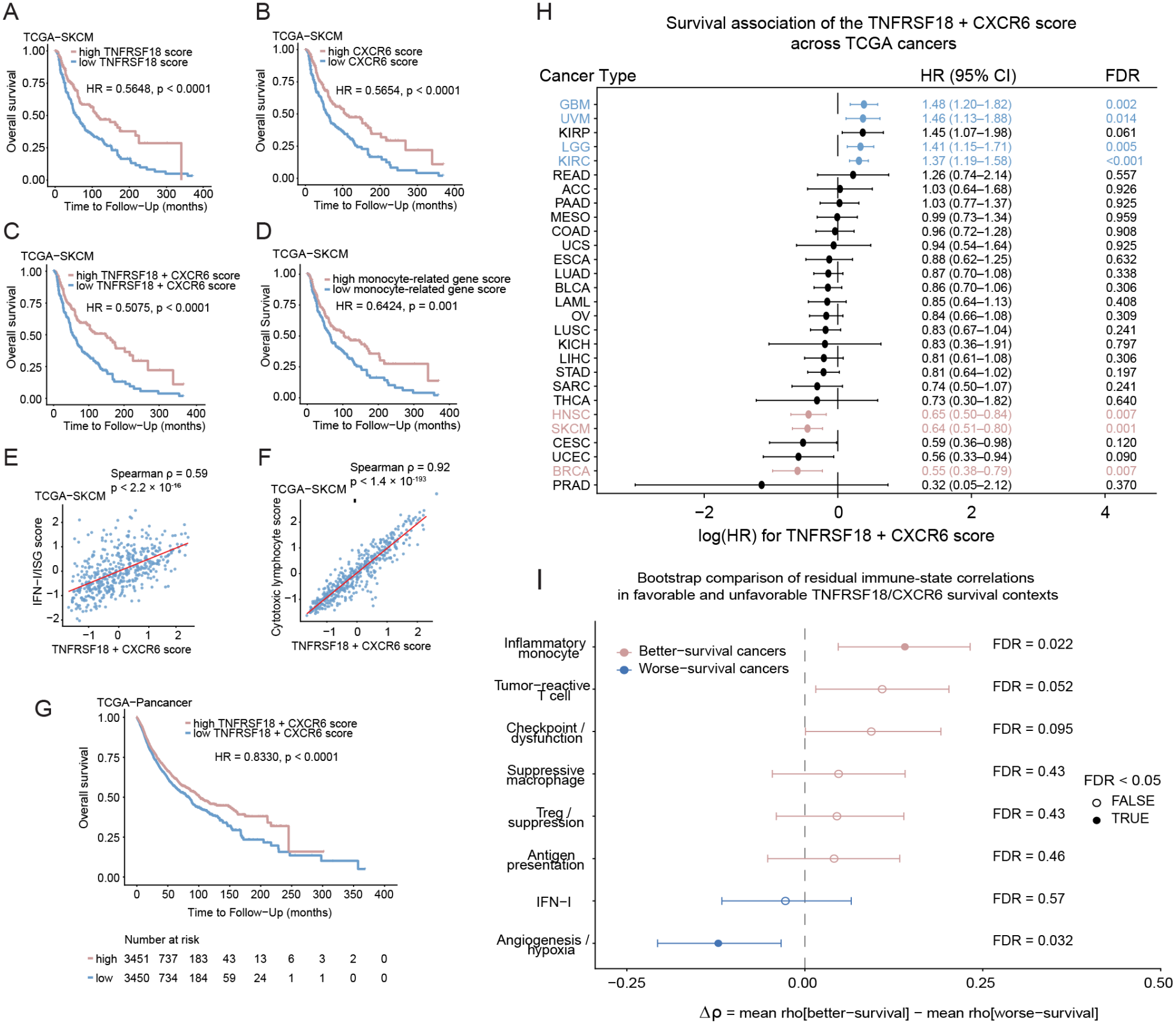
*TNFRSF18* and *CXCR6* expression are associated with favorable immune states and survival in human melanoma and other cancers. A, Overall survival of patients with high or low *TNFRSF18* expression score in the TCGA-SKCM cohort (n = 459). B, Overall survival of patients with high or low *CXCR6* expression score in the TCGA-SKCM cohort (n = 459). C, Overall survival of patients with high or low combined *TNFRSF18* and *CXCR6* expression scores in the TCGA-SKCM cohort (n = 459). D, Overall survival of patients with high or low monocyte-related gene expression scores in the TCGA-SKCM cohort (n = 459). E, Spearman correlation between the combined*TNFRSF18* and *CXCR6* expression score and IFN-I/ISG expression score in the TCGA-SKCM cohort (n = 459). **F,** Spearman correlation between the combined *TNFRSF18* and *CXCR6* expression score and the cytotoxic lymphocyte score in the TCGA-SKCM cohort (n = 459). **G,** Overall survival of patients with high (n = 3,451) or low (n = 3,450) combined *TNFRSF18* and *CXCR6* expression score in TCGA Pan-Cancer cohort. **H,** Survival associations of the combined *TNFRSF18* and *CXCR6* expression score across 28 TCGA cancer types (n = 9,713). **I,** Bootstrap comparison of cytotoxic lymphocyte score-adjusted residual correlations between the combined *TNFRSF18* and *CXCR6* expression score and immune-state signatures in cancers in which the score was associated with favorable (FDR < 0.05; HR < 1 in H) versus unfavorable (FDR< 0.05; HR > 1 in H) survival. Statistical significance was assessed using two-sided log-rank tests for Kaplan-Meier analyses (A-D, G), and two-sided Spearman’s rank correlation tests (E, F). Hazard ratios were estimated using univariable Cox proportional hazards regression (A-D, G, H). For cancer-specific Cox regression analyses, *P* values were adjusted for multiple comparisons using the Benjamini-Hochberg method (H). Circles in **I** indicate the difference in mean cancer-specific Spearman correlation coefficients (Δρ = mean ρ_favorable − mean ρ_unfavorable), and error bars indicate 95% bootstrap confidence intervals. Spearman’s rank correlation coefficient (ρ) and *P* values are indicated in the figure.

To assess whether the survival relationship extended beyond melanoma, we examined the *TNFRSF18+CXCR6* score across TCGA cancer types. Across the pooled pan-cancer cohort, high *TNFRSF18+CXCR6* expression was associated with improved overall survival (**Fig. 7G**), although the direction and magnitude of the association varied substantially among individual cancers (**Fig. 7H**). Significant favorable associations were observed in several tumor types, including melanoma, whereas other cancers showed associations in the opposite direction, indicating that the relationship between *TNFRSF18+CXCR6* expression and outcome is tumor-context dependent.

We therefore asked whether these divergent survival relationships were associated with distinct immune microenvironments. After accounting for cytotoxic lymphocyte-associated expression, we compared residual correlations between the *TNFRSF18+CXCR6* score and immune-state signatures in cancers with favorable versus unfavorable survival associations. The *TNFRSF18+CXCR6* score showed a stronger positive association with an inflammatory monocyte signature in favorable-survival contexts, whereas its association with an angiogenesis/hypoxia program was comparatively increased in unfavorable-survival contexts (**Fig. 7I**). Together, these analyses indicate that *TNFRSF18* and/or *CXCR6* expression are associated with more favourable outcome in human melanoma, suggesting relevance of our findings to human cancers, while its relationship with clinical outcome across cancers depends on the broader tumor immune context.

## Discussion

T cell activation is initiated by antigen recognition (signal 1), co-stimulation (signal 2) and cytokine signals such as IFN-I (signal 3) in secondary lymphoid organs, but much less is known about the additional signals that sustain CD8^+^ T cells after they enter peripheral tumor tissue. Co-stimulation of CD8^+^ T cells is classically considered in the context of CD28-dependent priming by cDC1 in lymphoid organs ^6, 7^. By contrast, inducible TNFR-family receptors such as GITR act later in the response, raising the possibility that they provide additional co-stimulatory support within peripheral tissues ^10, 11, 12^. Here, we demonstrate that an IFN-I inducible TNFSF ligand, GITRL, provides a localized post-priming co-stimulatory signal to effector CD8^+^ T cells within the tumor, to allow them to accumulate and persist in the hostile TME long enough to exert tumor control and form T_RM_-like populations. The finding that GITRL is predominantly expressed in the tumor rather than in the TDLN suggests that effects of GITRL are occurring locally in the tumor. Importantly, this signal was supplied by inflammatory MC rather than cDC, suggesting a division of labor between myeloid populations across different stages of the T cell response. As monocytes accumulate at higher numbers at sites of inflammation in the tissues compared to DC,^34^ and have previously been shown to increase rapidly in the tumor in response to IFN-I ^16, 17^, they are ideally placed to provide costimulatory signals in the TME. As this signal is temporally and spatially segregated from initial T cell priming, we refer to it as signal 4 for T cell activation ^10, 11, 12^.

Studies of GITR in cancer have largely focused on Treg modulation and therapeutic GITR agonism, whereas the contribution of endogenous GITR signaling within CD8^+^ T cells has been less well defined ^35, 36, 37, 38^. Using mixed bone marrow chimeras, we identify a CD8^+^ T cell-intrinsic role for GITR within the tumor microenvironment. GITR signaling promoted the accumulation of CD8^+^ T cells within tumors, whereas its effects on CD4^+^ T cells and on T cells in the TDLN were considerably smaller. These spatial and compartmental biases support a model in which endogenous GITR signaling primarily reinforces CD8^+^ T cell responses after tumor entry rather than during initial lymphoid priming. More broadly, these findings suggest that the consequences of TNFR-family co-stimulation are determined not only by receptor expression on activated T cells, but also by the spatial availability of their ligands within peripheral tissues.

Comparison of *Gitr*^+/+^ to *Gitr*^-/-^ CD8^+^ T cells within the tumor showed multiple features associated with activation, differentiation and tissue adaptation. The increased expression of CD25, PD-1, CD69, KLRG1 and CX3CR1 on *Gitr* ^+/+^ compared to *Gitr* ^-/-^ CD8 T cells in the tumor suggest that these cells represent activated effector T cells. Whether this is due to GITR allowing the persistence of these activated effector T cells in the TME or whether GITR directly induces these molecules is difficult to assess from these data. Ki67, a marker of proliferating T cells was also found to be higher on *Gitr*^+/+^ compared to *Gitr*^-/-^ T cells within the tumor, although the Ki67 signal overall was much lower in tumor associated T cells than in the CD8^+^ T cells in the TDLN, arguing that proliferation within the tumor is relatively minor compared to that in the TDLN. Moreover, our single cell transcriptome data showed that *Gitr^-/-^* T cells had higher expression of cell cycle genes compared to *Gitr^+/+^* T cells, suggesting that the major role of GITR in this model is not to drive proliferation of T cells. Previous work has shown that GITR signaling activates NF-κB to induce the pro-survival Bcl-2 family member Bcl-x_L_, which may also contribute to T cell accumulation ^39^. Consistently, our GSEA showed increased NF-κB signaling in the *Gitr*^+/+^ compared to *Gitr*^-/-^ T cells, consistent with the increased proportions of *Gitr*^+/+^ compared to *Gitr*^-/-^ CD8 T cells that we observed in the tumor of STING agonist treated mice. T cells also need to increase their biosynthetic pathways as they go through clonal expansion ^40, 41^. Consistently, our transcriptomics data suggested an effect of GITR in tumors on protein translation, which was confirmed by *in vitro* studies showing increased puromycin accumulation upon GITR ligation on activated T cells.

Among the GITR-dependent changes, CXCR6 was particularly notable because its GITR-dependent upregulation was strongly tumor-selective. We also analyzed previous scRNA-seq data on myeloid cells from STING agonist-treated B16.OVA tumors ^17^. *Cxcl16* was expressed by cells of the monocyte/macrophage lineage as well as on a population of DC that have been referred to as CCR7^+^ mregDC ^21^. Although *Cxcl16* transcripts were highest on the mregDC, the greater abundance of monocyte/macrophage lineage cells compared to mregDC in the STING agonist-treated tumors means that the monocyte/macrophage population is the most abundant source of CXCL16. Moreover, blockade of CXCL16 impaired STING agonist-mediated tumor control, supporting a functional role for the CXCR6–CXCL16 axis in this setting. The finding that CXCR6 is upregulated only in the tumor and not the TDLN, argues for local effects in the tumor, rather than an effect on trafficking from the TDLN to the tumor. CXCR6 has been reported to position cytotoxic CD8^+^ T cells within melanoma tumors to receive optimal survival signals ^21^.

Our findings on the CXCR6-dependence of STING agonist therapy of melanoma are consistent with previous studies in which CXCR6 on CD8 T cells was shown to be important in CD8 T cell retention in the tumor tissue and control of ovarian cancer or melanoma in mice.^20, 42^ Our study now provides a link between GITR and CXCR6, by showing that GITR intrinsically regulates CXCR6 expression on CD8 T cells in the TME. In the context of viral infection of the skin, CXCR6 promotes local survival of T cells, in part through limiting apoptosis, and is required CXCR6 is required for T_RM_ formation ^23^. Consistently, we show here that GITR^+/+^ T_RM_-like cells greatly outnumber GITR^-/-^ T_RM_-like cells following cure of melanoma.

In our analysis, we observed significantly higher CXCR6 and PD-1 expression in GITR^+/+^ compared with GITR^-/-^ CD69^+^CD103^+^ T_RM_-like cells at former tumor sites, whereas TCF-1 expression was higher in *Gitr*^+/+^ cells in both local and distal skin. This finding is consistent with previous studies showing a role for CXCR6 in positioning T_RM_ in the tissues such as brain, lung and skin, and elevated CXCR6 is consistent with enhanced local retention or niche positioning, while increased PD-1 may reflect a history of local activation or antigen encounter^19, 22, 23, 42, 43^.

The broader increase in TCF-1 suggests that GITR signaling may also help maintain a less terminally differentiated, memory-associated state within skin CD69^+^CD103^+^ T_RM_-like cells. CD69^+^CD103^+^ T_RM_-like cells contribute to melanoma surveillance and durable antitumor protection, whereas CD103^-^ resident populations are more heterogeneous ^29^. The CD69^+^CD103^-^ T cells may also reflect local antigen exposure leading to CD69 induction ^44^. Together, these findings suggest that GITR signaling supports the persistence of a CXCR6-high, locally adapted CD69^+^CD103^+^ T_RM_-like population at former tumor-bearing sites.

Finally, analysis of human cancer datasets suggests that the GITR-CXCR6 axis may extend beyond mouse models. Higher TNFRSF18 and CXCR6 expression is associated with improved survival in melanoma and other cancers, and correlated with immune, IFN-I-responsive, and cytotoxic transcriptional programs, although the strength and direction of these associations varied across cancer types.

In conclusion, our findings identify a tumor-localized IFN-I-licensed MC-GITRL-GITR axis that provides post-priming co-stimulation to activated CD8^+^ T cells within tumors to promote CXCR6 expression to improve tumor control. More broadly, the data support a model in which distinct costimulatory signals are provided sequentially by different APC as the T cells move from the TDLN to the tumor tissue.

## Methods

### Study Design

This study was designed to investigate whether IFN-I-induced GITRL expression on MC provides local co-stimulation to CD8^+^ T cells within tumors to promote tumor control. The primary experimental model involved intradermal inoculation of B16F10.OVA melanoma cells, followed by intratumoral administration of the STING agonist ADU-S100 when tumors reached approximately 100 mm³. Mixed bone marrow chimeras containing IFNAR1-sufficient and -deficient cells were used to assess cell-intrinsic IFN-I signaling in MC. Conditional deletion of GITRL in CCR2- or Zbtb46-expressing cells was used to determine the contribution of distinct myeloid lineages to tumor control. Mixed bone marrow chimeras containing GITR-sufficient and -deficient T cells were used to investigate the T-cell-intrinsic role of GITR signaling.

### Mice

Animal studies were approved by the University of Toronto Animal Care Committee in accordance with the Canadian Council on Animal Care. Mice were housed under specific pathogen-free conditions. CD45.2 (C57BL/6), CD45.1 (B6.SJL-*Ptprc^a^Pepc^b^*/BoyCrCrl) and OT-I mice (C57BL/6-Tg(TcraTcrb)1100Mjb/Crl) were purchased from Charles River Laboratories (St. Constant, QC, Canada). Pmel-1 (B6.Cg-*Thy1^a^*/Cy Tg(TcraTcrb)8Rest/J), *Zbtb46*-Cre (B6.Cg-*Zbtb46^tm^*^3.1^*^(cre)Mnz^*/J), *Ifnar1*^-/-^ (B6(Cg)-Ifnar1^tm1.2Ees^/J), and Thy1.1 (B6.PL-*Thy1^a^*/CyJ) were purchased from The Jackson Laboratory (Bar Harbor, ME, USA). *Gitr*^-/-^ mice were originally provided by Dr. C. Riccardi (University of Perugia) and Dr. P. Pandolfi (Harvard Medical School) and were extensively backcrossed onto the C57BL/6 background ^45, 46^. *Ccr2*-Cre mice were kindly provided by Tobias Hohl (Memorial Sloan Kettering Cancer Center) ^47^. *Gitrl^fl/fl^* mice were generated for us under contract by Ozgene (Murdoch, WA, Australia). *Gitrl^fl/fl^ Ccr2*-Cre^+/-^ and *Gitrl^fl/fl^ Zbtb46*-Cre^+/-^ strains were generated in house and Cre^+/-^ mice were bred with their Cre^-/-^ counterparts to generate a 50:50 mix of Cre^+/-^ and Cre^-/-^ littermate mice. CD45.1/.2 mice were bred in-house. Age- and sex-matched male and female mice (6-10 weeks old) were used for experiments. All genotyping primers are provided in **Table S1.**

### Cell culture

The melanoma cell lines B16F10.OVA and YUMM1.7.OVA were obtained from Dr. Tracy McGaha (Princess Margaret Hospital, University of Toronto) and Dr. Mauro Di Pilato (The University of Texas MD Anderson Cancer Center), respectively. The cell lines were maintained at 37°C with 5% CO_2_ in DMEM supplemented with 10% heat-inactivated FBS, penicillin, streptomycin, glutamine and pyruvate.

### Genotyping of *Gitrl* conditional knockout mice

Tumor and TDLN MC (CD26^-^CD11b^+^Ly6G-Ly6C) were FACS-sorted from *Gitrl^fl/fl^ Ccr2*-Cre^+/-^ and *Gitrl^fl/fl^ Ccr2*-Cre^-/-^ littermate mice 2 days after ADU-S100 treatment. Genomic DNA was extracted using the PureLink Genomic DNA Mini Kit (Invitrogen). The *Tnfsf18* locus was amplified using primers described in **Table S1** with Q5 Hot Start High-Fidelity DNA Polymerase. The unrecombined and recombined alleles generated products of 2,827 bp and 149 bp, respectively. PCR products were resolved by agarose gel electrophoresis.

### *In vivo* tumor experiments

Mice were anesthetized with isoflurane and 1 x 10^6^ B16F10.OVA or YUMM.OVA cells were injected intradermally (i.d.) or subcutaneously (s.c.) into the skin on the right flank in 50 µl D-PBS.

Tumors were measured with calipers and volumes were calculated using the formula (length x width^2^)/2. Mice were randomized into groups with similar average tumor sizes on the day of treatment. At days 10-12, when tumors reached an average volume of 100 mm^3^ (5-7 mm wide), mice were treated with a single intratumoral injection of 10-25 µg of ADU-S100 (MedChemExpress) or MSA-2 (MedChemExpress) in 50 µl D-PBS, or D-PBS as vehicle control. Mice were monitored daily and euthanized when tumors reached a tumor volume of 1500 mm^3^ or displayed severe ulceration. For CXCL16 blockade experiments, mice were treated intratumorally with 10 µg of anti-CXCL16 antibody (Bio X cell) or IgG1 isotype control (Bio X cell) every 2 days for a total of three doses, starting on the same day as STING agonist or vehicle control treatment. For long-term memory experiments, mice were treated with three doses of 10 µg of ADU-S100 (MedChemExpress) on day 0, 3, and 7. Mice that achieved complete tumor regression were euthanized and tissues were harvested on day 40.

### Mixed bone marrow chimeras and adoptive T-cell transfers

To generate *Gitr*^+/+^: *Gitr*^-/-^ mixed bone marrow chimeras, Thy1.1 mice were irradiated with two doses of 550 rad separated by 4 h, and the hematopoietic system was reconstituted by intravenous injection of a 1:1 mixture of *Gitr*^+/+^ CD45.1 and *Gitr*^-/-^ CD45.2 bone marrow cells, for a total of 5 x 10^6^ cells/mouse. Mice were provided neomycin sulfate in the drinking water (2 mg/mL) for 2 weeks following irradiation. Chimerism was assessed in peripheral blood 90 days later, prior to tumor cell inoculation. *Ifnar1*^+/+^: *Ifnar1*^-/-^ mixed bone marrow chimeras were generated using a similar protocol as use dfor for Gitr chimeras, as previously described ^17^. For adoptive T-cell transfer experiments, splenocytes from *Gitr*^+/+^ Thy1.1 Pmel-1 and *Gitr*^-/-^ Thy1.1/.2 Pmel-1 were stimulated with 0.2 µM gp100 peptide (AnaSpec) for 24 h at 37°C. CD8^+^ T cells were then isolated using a mouse CD8a^+^ T Cell Isolation Kit and LS column (Miltenyi Biotec). One day prior to STING agonist or vehicle control treatment, tumor-bearing CD45.2 Thy1.2 C57BL/6 mice were irradiated with 550 rad and intravenously injected with a 1:1 mixture of *Gitr*^+/+^ Thy1.1 Pmel-1 and *Gitr*^-/-^ Thy1.1/.2 Pmel-1 for a total of 3 x 10^6^ cells per mouse.

### Tissue processing

Tumor tissues were processed using a previously described protocol ^17^. Briefly, excised tumors were minced and enzymatically dissociated for 30 min at 37°C with shaking at 250 rpm in HBSS containing collagenase IV (825 U/mL) and DNase I (0.1 mg/mL). Digested tissues were mechanically dispersed, passed through 70-µm cell strainers, washed in RPMI containing 10% FBS, and adjusted to 100 mg tissue/mL. Skin was cut into small pieces and digested in 1 mL HBSS containing 1720 U/mL collagenase IV (Invitrogen, Carlsbad, CA) and 0.1 mg/mL DNase I for 1 h at 37°C with shaking at 250 rpm. Skin cell suspensions were then mechanically disrupted and filtered through a 70 µm strainer, washed once in RPMI containing 10% FBS, resuspended at 120 mg tissue/ml in RPMI containing 10% FBS. Tumor-derived single-cell suspensions from T cell adoptive transfer experiments were resuspended in 10% Percoll/RPMI and layered over 90% Percoll/RPMI. Samples were centrifuged for 25 min at 615 × g at 20°C with the brake off, and cells at the gradient interface were collected and washed before downstream analysis. For intracellular cytokine staining, tumor single cell suspensions were enriched using a Dead Cell Removal kit (Miltenyi Biotec) before peptide restimulation. Lymph nodes and spleens were mechanically disrupted through a 70 µm strainer to obtain single-cell suspensions. Spleens were treated with ACK red blood cell lysis buffer.

### *Ex vivo* GITR stimulation and puromycin incorporation

Six-well plates were coated with 2 mL of 10 ug/mL anti-rat IgG (Jackson ImmunoResearch) in 50 mM Tris-Cl buffer (pH 9.4) for 24 h at 4°C. The anti-rat IgG coated plates were subsequently coated with 10 ug/mL anti-GITR antibody (clone DTA-1; purified in-house from the hybridoma line kindly provided by Dr. Shimon Sakaguchi, Osaka University)^48^ or IgG2a isotype control (Bio X cell) for an additional 24 h at 4°C. Splenocytes from *Gitr*^-/-^ OT-I and *Gitr*^+/+^ OT-I mice were stimulated with 0.1 uM OVA_257-264_ peptide (AnaSpec) for 24 h at 37°C. CD8^+^ T cells were then isolated using a mouse CD8a^+^ T Cell Isolation Kit and LD columns (Miltenyi Biotec). Following isolation, CD8^+^ T cells were incubated on the antibody-coated plates for 4 h at 37°C for the puromycin incorporation assay. Following incubation, cells were transferred to 96-well bottom plates in triplicate. The translation initiation inhibitor harringtonine was added at a final concentration of 2 ug/mL to the corresponding control wells 30 min before puromycin addition and incubated at 37°C. Puromycin was added to corresponding wells at a final concentration of 10 µg/mL and cells were incubated for 15 min at 37°C before flow cytometric staining.

### Flow cytometry

Cells were stained for 15 min with eFluor 506 Viability Dye diluted in PBS, washed, and incubated with anti-CD16/CD32 antibodies to block Fc receptors. Following stimulation, cells were stained with viability dye and surface antibodies as described above, fixed and permeabilized with Foxp3/transcription factor staining buffer for 30 min at room temperature, and stained with intracellular antibodies for 30 min at 4 °C. Cytokine-producing CD8⁺ T cells were defined using Boolean gating as cells positive for at least one of IFN-γ, TNF-α or IL-2. H-2K^b^/TRP-2 and H-2K^b^/SIINFEKL monomers were obtained from the NIH tetramer facility (Atlanta, GA) and conjugated with streptavidin APC or streptavidin PE- to generate tetramers and incubated for 1 h at room temperature before surface antibody staining. For intracellular cytokine staining, cells isolated from TDLN and tumors were stimulated for 5 h at 37 °C with a peptide pool containing 2 µM each of TRP-2, SIINFEKL and gp100 peptides in the presence of GolgiPlug (0.5 µL/mL; BD Biosciences) and GolgiStop (0.5 µL/mL; BD Biosciences) prior to surface staining. Cells were then fixed and permeabilized with BD Cytofix/Cytoperm buffer for 20 min, followed by intracellular staining for 30 min at 4°C. Antibodies used for flow cytometry are listed in **Table S2**. Data were acquired using an LSRFortessa X-20, FACSymphony™ A3, or FACSymphony™ A5 with FACSDiva software (BD Biosciences) and analyzed with FlowJo (Tree Star) or R. Absolute cell numbers were determined using 123count eBeads (Invitrogen).

### Spectral flow cytometry analysis in R

Pre-gated and compensated FCS files were imported into R and analyzed using the flowCore, flowVS, FlowSOM, and Rtsne packages. Fluorescence intensities were arcsinh-transformed using marker-specific cofactors for unsupervised analysis. Selected phenotypic markers were used for FlowSOM clustering and t-SNE visualization, with cells grouped into five metaclusters. Cluster frequencies were calculated within treatment and donor groups. For heatmap visualization of cluster phenotypes, MFI was calculated from the untransformed fluorescence values for each marker within each cluster on a per-mouse basis and then averaged across mice. Average MFI values were standardized by row (z-score) across clusters for each marker. For heatmap visualization of marker expression across tissues, treatments, and GITR genotypes, the corresponding mouse-level MFI values were averaged and standardized by row (z-score).

### Single-cell RNA-sequencing sample preparation

*Gitr*^+/+^:*Gitr*^-/-^ mixed bone marrow chimeras were inoculated with 1 x 10^6^ B16F10.OVA cells intradermally and a single dose of ADU-S100 or vehicle control was administered intratumorally on day 12. TDLN and tumors were harvested 3 days post-treatment. TDLN and tumors were processed as described above. Live, single cell suspensions from tumors were enriched using a Dead Cell Removal kit (Miltenyi Biotec) before staining for Fluorescence-Activated Cell Sorting.

Cells were stained with eF506 fixable viability dye in PBS for 15 min on ice, then washed. Fc receptors were blocked with anti-CD16/CD32 antibodies for 10 min before staining with fluorophore-conjugated antibodies (for FACS) and TotalSeq-C antibodies (BioLegend) in D-PBS containing 2% FBS for 30 min on ice. Distinct Hashtag antibodies were used to distinguish individual mice and tissue (TDLN or tumor), and barcoded anti-CD45.1 and anti-CD45.2 antibodies were used to distinguish *Gitr*^+/+^ and *Gitr*^-/-^ cells. Cells were washed three times with D-PBS and sorted on a BD FACSymphony^TM^ S6 SE (live CD45^+^ Thy1.1^-^ TCRβ^+^ CD44^+^ cells). Equal numbers of cells from four vehicle- and four ADU-S100-treated barcoded samples were pooled at a 1:1 ratio immediately before partitioning on the 10X Chromium Controller. Libraries were prepared using Chromium Single Cell 5′ Immune Profiling v3.0 according to the manufacturer’s instructions in conjunction with CITE-Seq and Cell Hashing protocols from the New York Genome Center Technology Innovation Lab.

### scRNA-seq analysis

Sequencing reads from the mRNA library were processed using the Cell Ranger Single Cell Software Suite (10x Genomics) to generate gene-by-cell expression matrices. Filtered feature-barcode matrices containing gene-expression and antibody-capture counts were imported into Seurat v5 in R (v4.4.2) from 10x Genomics H5 files. A Seurat object was generated from the RNA count matrix, retaining genes detected in at least three cells and cells with at least 200 detected genes. Additional quality-control filtering was performed based on the distributions of detected genes and total RNA counts, with cells containing ≥12% mitochondrial transcripts excluded. Doublets were identified using scDblFinder and excluded from downstream analysis. Hashtag oligonucleotide counts were CLR-normalized and demultiplexed using Seurat HTODemux; only cells classified as singlets for both mouse- and tissue-hashtag assignments were retained. RNA counts from retained singlets were normalized in Seurat, highly variable features were identified, and expression values were scaled prior to principal component analysis. Fifty principal components were calculated, and the first 20 principal components were used for nearest-neighbor graph construction, graph-based clustering at a resolution of 0.6, and UMAP dimensionality reduction. Cluster-enriched genes were identified using Seurat’s FindAllMarkers function with a two-sided Wilcoxon rank-sum test, requiring expression in at least 25% of cells and an average log2 fold-change >0.25. Genes with Benjamini-Hochberg-adjusted *P* < 0.05 were considered significant. Cell clusters were manually annotated based on differentially expressed genes and canonical lineage- and cell-state markers. γδ T-cell, B-cell contaminant, low-confidence quiescent T-like, and IL-17-like innate/γδ T-cell clusters were excluded from downstream analyses.

### CD8 T-cell pseudo-bulk heatmap

CD8 T cells were identified based on ADT expression and stratified by genotype, treatment, tissue, and mouse. RNA counts were aggregated to the pseudo-bulk level for each tissue × treatment × genotype × mouse combination using Seurat. Pseudo-bulk count matrices were normalized with edgeR and transformed using the voom method in limma. Expression values were then averaged within each of the eight tissue-treatment-genotype groups. Selected genes representing effector, STING/IFN, biosynthetic and cellular-fitness, proliferation, trafficking/survival, stress-related, and metabolic programs were visualized using ComplexHeatmap after row-wise z-score transformation of the averaged log-expression values. Rows and columns were displayed in predefined biological groupings without hierarchical clustering.

### Gene set enrichment analysis

Gene set enrichment analysis was performed on CD8 T cells using the clusterProfiler package in R. Differential expression between the indicated tissue, treatment, and genotype groups was calculated using Seurat FindMarkers with no minimum log-fold-change or expression-frequency threshold. Genes were ranked by average log2 fold-change and analyzed by GSEA against the MSigDB Hallmark gene sets for *Mus musculus* obtained using msigdbr, together with custom gene sets representing core effector, STING/IFN, biosynthetic fitness, proliferation, and trafficking programs. The complete gene composition of each custom module is provided in **Table S3**. Normalized enrichment scores and Benjamini-Hochberg-adjusted *P* values were obtained using clusterProfiler::GSEA. Enrichment curves for selected pathways were visualized using enrichplot and fgsea.

### TCGA database analysis

TCGA-SKCM gene-expression and survival data were obtained from the UCSC Xena Browser (https://xenabrowser.net), and pan-cancer clinical outcome data were obtained from the TCGA Pan-Cancer Clinical Data Resource (TCGA-CDR) ^49^. For TCGA-SKCM, patients were stratified into high- and low-expression groups using the median expression score, and overall survival was assessed by Kaplan–Meier analysis with two-sided log-rank tests. Hazard ratios were estimated using univariable Cox proportional hazards regression. Associations between the combined *TNFRSF18* and *CXCR6* expression score and immune-state scores were assessed using Spearman rank correlation. The IFN-I/ISG, cytotoxic lymphocyte, and immune-state gene signatures used in these analyses are listed in **Table S4**. For pan-cancer analyses, gene expression was standardized within each cancer type before calculation of the combined *TNFRSF18* and *CXCR6* score. Cancer-specific survival associations were assessed using univariable Cox proportional hazards regression. Cancer types with fewer than 50 evaluable patients or fewer than 10 overall-survival events were excluded, and *P* values were adjusted using the Benjamini-Hochberg method. Differences in cytotoxic lymphocyte score-adjusted residual correlations between favorable- and unfavorable-survival cancer groups were assessed using 5,000 within-cancer bootstrap resamples, with *P* values adjusted across immune-state signatures using the Benjamini-Hochberg method.

### Statistics

Statistical analyses were performed using GraphPad Prism 10.6 or R v4.4.2 as indicated. Statistical tests are described in the corresponding figure legends. All error bars represent s.e.m. unless otherwise indicated.

## Acknowledgements

We thank Birinder Ghumman for technical assistance. We thank University of Toronto Centre for Immune Analytics Core Facility (RRID: SCR_027612) for flow cytometry services and the Princess Margaret Genomics Centre (RRID: SCR_027524) for single-cell genomics services. We thank Dr. Mauro Di Pilato (The University of Texas MD Anderson Cancer Center) for providing the YUMM1.7.OVA cell line, Dr. Tracy McGaha (Princess Margaret Cancer Centre) for providing the B16F10.OVA cell line, Dr. Tobias Hohl (Memorial Sloan Kettering Cancer Center) for providing the Ccr2-Cre mouse line and the NIH Tetramer Core Facility (NIH Contract 75N93020D00005 and RRID: SCR_026557) for providing biotinylated H-2K^b^/SIINFEKL and biotinylated H-2K^b^/ SVYDFFVWL monomers used in this study. We thank Drs. Dana Philpott and Jen Gommerman for critical review of the manuscript.

## Author contributions

T.Y, T.H.W. and M.G. conceptualized and designed the study. T.Y. and T.H.W. wrote the manuscript. T.Y. performed the majority of the experiments with the help of M.G., Y.A., J.Y., C.d.A.H, M.L., and K.K.M.Y. T.Y. performed the majority of the data analyses, including the scRNA-seq analysis. T.Y. performed the spectral flow cytometry analysis in R by adapting and modifying initial code provided by C.d.A.H. T.H.W. acquired funding for the study. All authors read, revised, and approved the manuscript.

## Data availability

The single-cell multi-omic data for *Gitr*^+/+^: *Gitr*^-/-^ mixed bone marrow chimeras will be made publically available in the NCBI Gene Expression Omnibus (GEO) after peer reviewed publication. The single-cell multi-omic data for *Ifnar1*^+/+^: *Ifnar1*^-/-^ mixed bone marrow chimeras are publicly available in the NCBI GEO under access number GSE297709.

---

**Extended Data Fig. 1:**
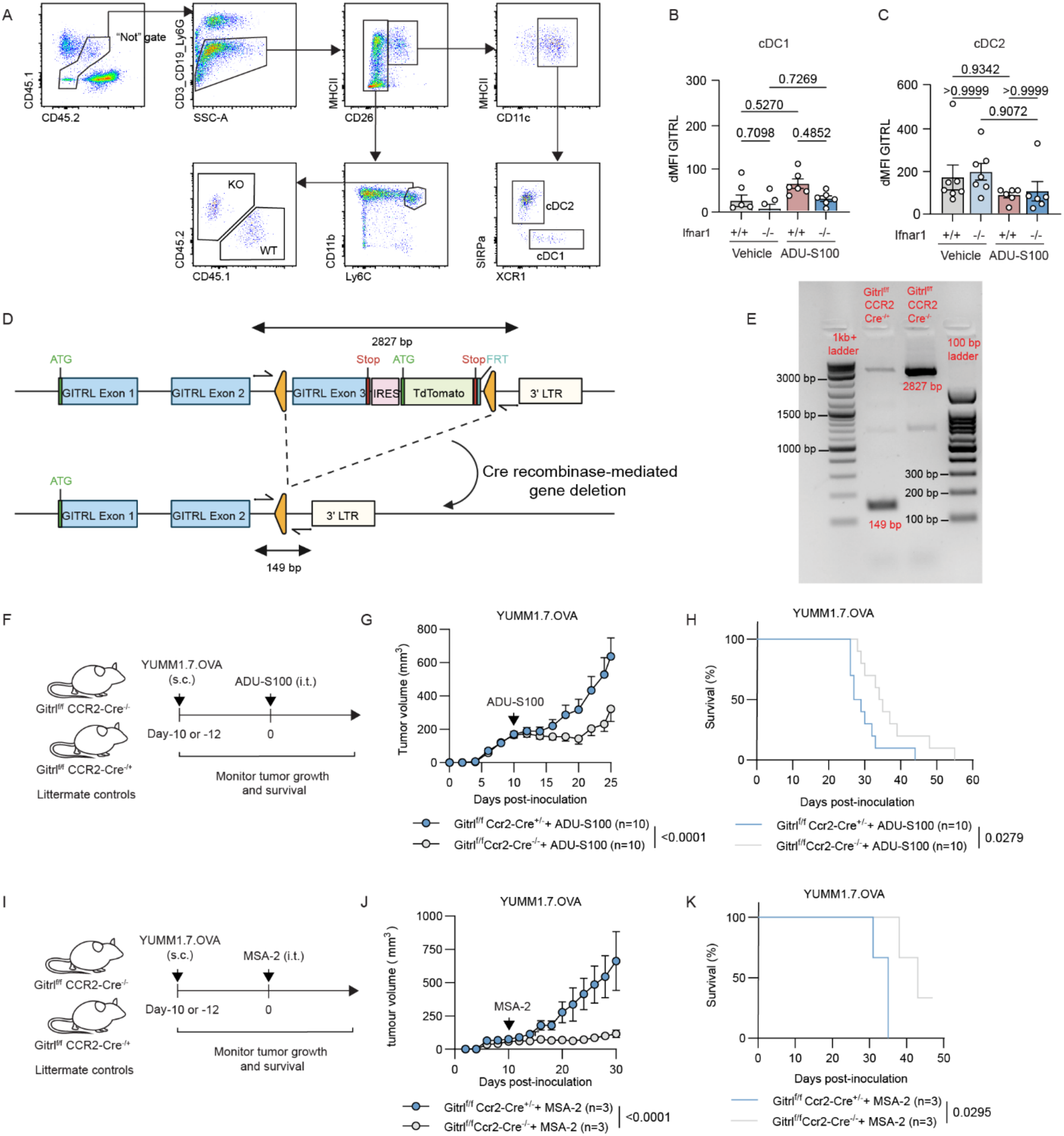
Induction of GITRL on CCR2-lineage, but not cDC, supports STING agonist-mediated tumor control. **A**, Representative gating strategy showing cDC1, cDC2 and MC gating and *Ifnar1*^+/+^ (CD45.1) and *Ifnar1*^-/-^ (CD45.2) in *Ifnar1*^+/+^: *Ifnar1*^-/-^ mixed bone marrow chimeras. Experimental workflow is depicted in Fig. 1C. **B, C,** Quantification of GITRL ΔMFI on paired *Ifnar1^+/+^* and *Ifnar1^-/-^* cDC1 (B) and cDC2 (C) on day 2 after ADU-S100 (n = 6) or vehicle (n = 7) treatment. **D,** Schematic of the *Gitrl* locus. GITRL exon3, knocked in with IRES-tdtomato cassette, is flanked by loxP sites (orange triangles) after Flp recombinase-mediated neo^r^ removal (Top). The tdtomato fluorescent signal was undetectable by flow cytometry. Forward and reverse primer are indicated by black half-arrows. PCR amplification of the floxed GITRL exon3 allele produces a 2827 bp product. In the presence of a *Ccr2*-Cre recombinase, the segment between the two loxP site is excised (Bottom). PCR amplification of the resulting KO allele results in a 149 bp product**. E,** Representative PCR results of inflammatory Ly6C^hi^ MC sorted from B16F10.OVA tumors of *Gitrl*^fl/fl^ *Ccr2*-Cre^-/+^ (n =1) and *Gitrl*^fl/fl^ littermate mice (n = 1) using FACS BD Aria II. Ly6C^hi^ MC gating is the same as in panel A. **F,** Experimental workflow for panels (G, H). *Gitrl^fl/fl^* (n = 10) and *Gitrl^fl/fl^ Ccr2-Cre* mice (n = 10) were inoculated with YUMM1.7.OVA tumors and treated with ADU-S100 or vehicle 12 days later. **G, H,** Tumor growth (G) and survival (H) of YUMM1.7.OVA tumor-bearing *Gitrl^fl/fl^* and *Gitrl^fl/fl^ Ccr2-Cre* littermate mice. **I,** Experimental workflow for panels (J, K). *Gitrl^fl/fl^* (n= 3) and *Gitrl^fl/fl^ Ccr2-Cre* mice (n = 3) were inoculated with YUMM1.7.OVA tumors and treated with MSA-2 or vehicle 12 days later. **J, K,** Tumor growth (J) and survival (K) of YUMM1.7.OVA tumor-bearing *Gitrl^fl/fl^* and *Gitrl^fl/fl^ Ccr2-Cre* littermate mice. ΔMFI values were calculated after subtraction of the corresponding FMO control. Statistical significance was assessed using three-way repeated-measures ANOVA with Tukey’s multiple-comparisons test (B-C), two-way repeated-measures ANOVA with Tukey’s multiple-comparisons test (G, J), or log-rank (Mantel-Cox) test (H, K). Data in B, C, G, H, J and K are pooled from at least two independent experiments. Data in E are representative of two independent experiments. Error bars represent mean ± s.e.m. *P* values are indicated in the figure.

**Extended Data Fig. 2:**
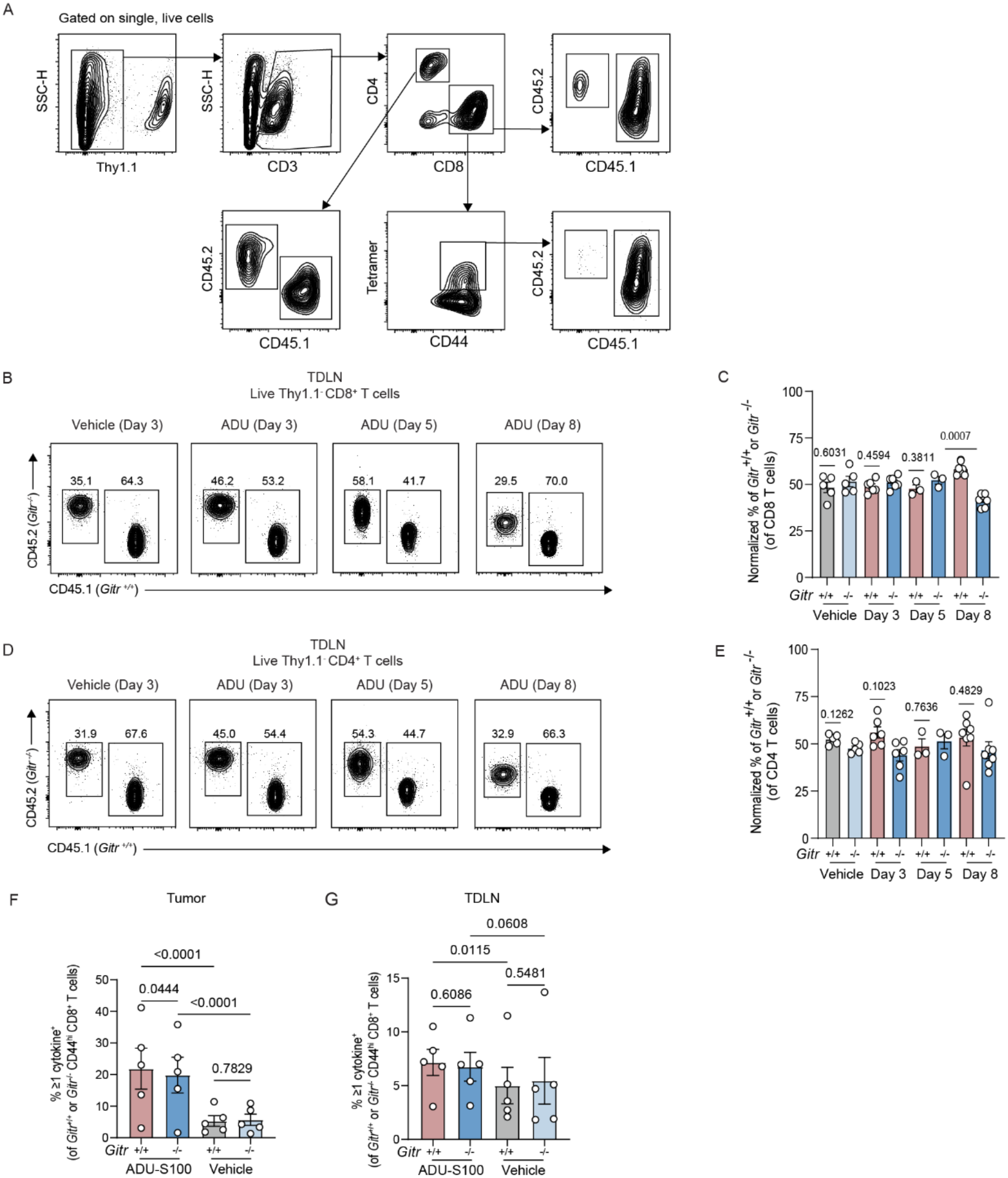
GITR signaling has limited effects on T cell accumulation in the TDLN and enhances cytokine production in tumors. **A**, Representative gating strategy for identification of donor *Gitr*^+/+^ (CD45.1) and *Gitr*^-/-^ (CD45.2) CD8 T cells and CD4 T cells in *Gitr*^+/+^: *Gitr*^-/-^ mixed bone marrow chimeras. Experimental workflow is depicted in Fig. 2A. **B, C,** Representative flow cytometry plots (B) and quantification of normalized *Gitr*^+/+^ and *Gitr*^-/-^ frequencies (C) among total donor CD8^+^ T cells in the TDLN on day 3 after vehicle treatment (n =5) or days 3 (n = 6), 5 (n = 3) and 8 (n =7) after ADU-S100 treatment. **D, E,** Representative flow cytometry plots (D) and quantification of normalized *Gitr*^+/+^ and *Gitr*^-/-^ frequencies (E) among total donor CD4^+^ T cells in the TDLN at the indicated time points. **F, G,** Frequency of donor CD44^hi^ CD8^+^ T cells producing at least one cytokine (IFNƴ/TNFα/IL-2) among *Gitr*^+/+^ and *Gitr*^-/-^ cells in tumors (F) and TDLN (G) following ADU-S100 (n = 5) or vehicle (n = 5) treatment. For data in panels C, E, the frequencies of *Gitr*^+/+^ and *Gitr*^-/-^ cells were normalized to the pre-inoculation frequencies of *Gitr*^+/+^ and *Gitr*^-/-^ cells in peripheral blood within each mouse. Statistical significance was assessed using one-sample t-test (C, E) to compare the normalized frequency of *Gitr*^+/+^ cells to a hypothetical value of 50 that corresponds to no competitive advantage, or three-way repeated-measures ANOVA with Tukey’s multiple-comparisons test (F, G). Data are pooled from at least two independent experiments. Error bars represent mean ± s.e.m. *P* values are indicated in the figure.

**Extended Data Fig. 3:**
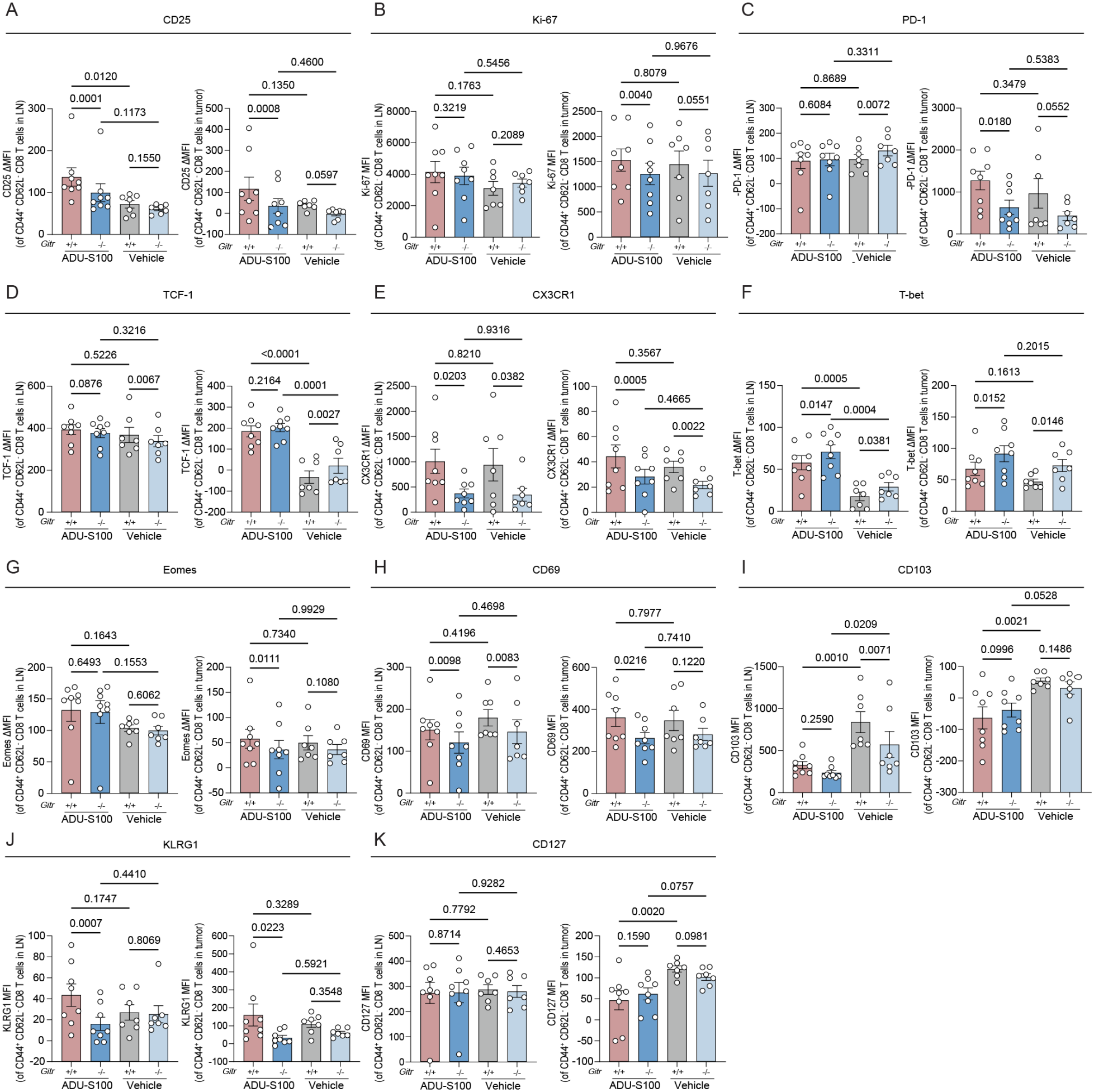
GITR signaling alters activation, differentiation and tissue-associated phenotypes of CD8 T cells. Experimental workflow is depicted in Fig. 3A. A-K, Expression quantification of CD25 (A), Ki-67 (B), PD-1 (C), TCF-1 (D), CX3CR1 (E), T-bet (F), Eomes (G), CD69 (H), CD103 (I), KLRG1 (J), and CD127 (K) in *Gitr*^+/+^ and *Gitr*−/− CD44^+^CD62L^-^CD8^+^ T cells from TDLN (left) and tumors (right) of mixed bone marrow chimeras 3 days after ADU-S100 (n = 8) or vehicle treatment (n = 7). ΔMFI values were calculated after subtraction of the corresponding FMO control. Statistical significance was assessed using two-way repeated-measures ANOVA with Šídák’s multiple-comparisons test. Data are pooled from at least two independent experiments. Error bars represent mean ± s.e.m. *P* values are indicated in the figure.

**Extended Data Fig. 4:**
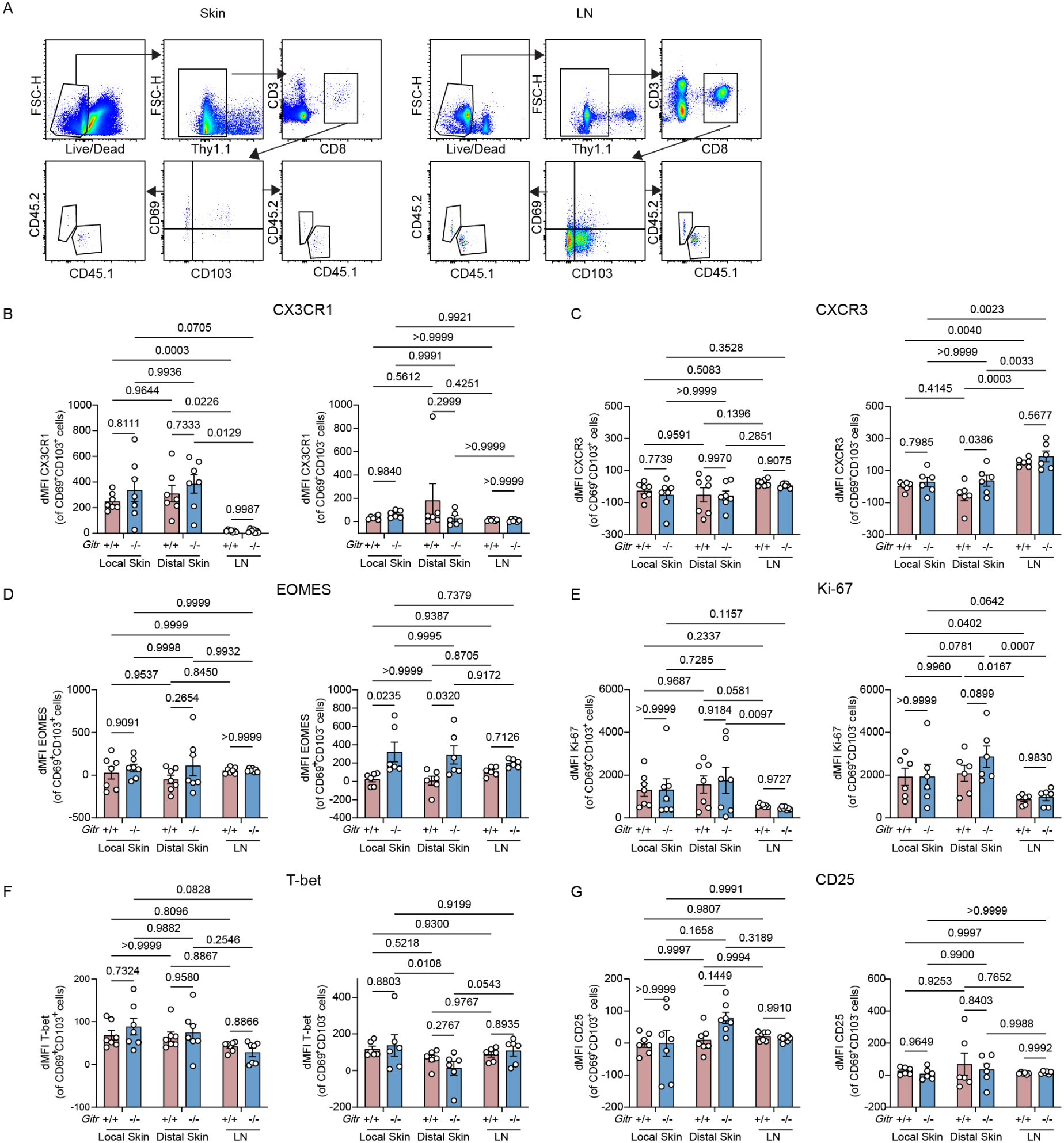
Phenotypic characterization of CD8^+^ CD69^+^CD103^+^ and CD69^+^CD103^-^ T_RM_-like cells. **A**, Representative gating strategy for identification of donor *Gitr*^+/+^ (CD45.1) and *Gitr*^-/-^ (CD45.2) CD69^+^CD103^+^ and CD69^+^CD103^-^ CD8^+^ T cells in skin and TDLN from *Gitr*^+/+^: *Gitr*^-/-^ mixed bone marrow chimeras. Experimental workflow is depicted in Fig. 4A. **B-G,** Expression of CX3CR1 (B), CXCR3 (C), Eomes (D), Ki-67 (E), T-bet (F), and CD25 (G) in *Gitr*^+/+^ and *Gitr*^-/-^ CD69^+^CD103^+^ cells (left; n = 7) and CD69^+^CD103^−^ cells (right; n = 6) from local skin, distal skin and TDLN. ΔMFI values were calculated after subtraction of the corresponding FMO control. Statistical significance was assessed using two-way repeated-measures ANOVA with Šídák’s multiple-comparisons test. For expression analyses of the CD69^+^CD103^-^ subset, one sample was excluded from the analysis due to absent *Gitr*^-/-^ population. Data are pooled from at least two independent experiments. Error bars represent mean ± s.e.m. *P* values are indicated in the figure.

**Extended Data Fig. 5:**
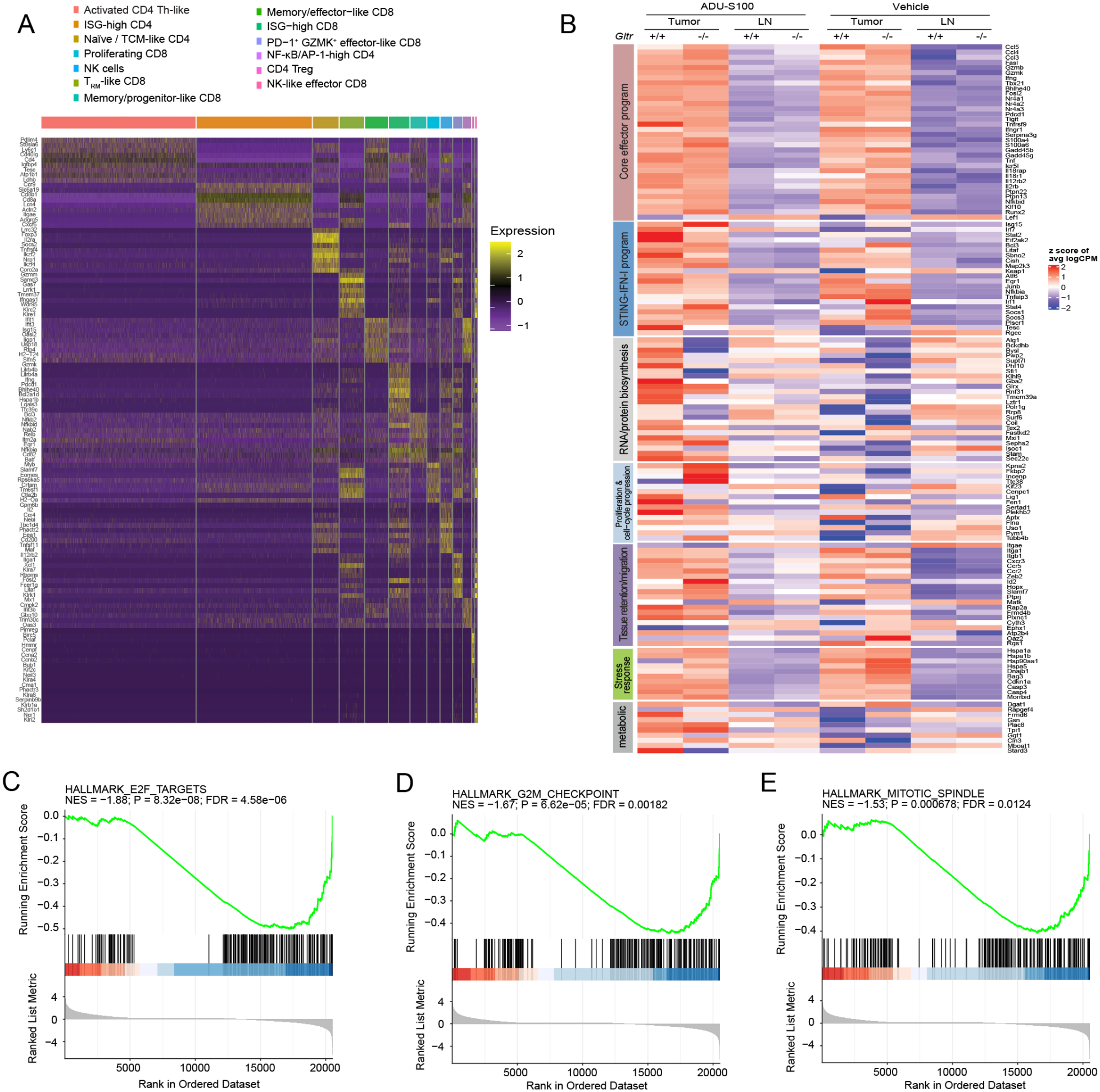
Single-cell transcriptional profiling of tumor and TDLN T cells reveals GITR-associated differences in biosynthetic and cell-cycle programs. **A**, Heatmap showing expression of representative marker genes used to annotate transcriptionally defined cell clusters identified by single-cell RNA sequencing. **B,** Pseudobulk heatmap of selected genes associated with core effector function, STING–IFN-I signaling, RNA/protein biosynthesis, proliferation and cell-cycle progression, tissue retention/migration, stress responses, and metabolism in *Gitr*^+/+^ and *Gitr*^-/-^ CD8^+^ T cells from tumors and TDLN following ADU-S100 or vehicle treatment. Values are shown as z scores of average logCPM. **C-E,** Gene set enrichment analysis (GSEA) plots showing enrichment of HALLMARK_E2F_TARGETS (C), HALLMARK_G2M_CHECKPOINT (D), and HALLMARK_MITOTIC_SPINDLE (E) in *Gitr*^-/-^ relative to *Gitr*^+/+^ CD8^+^ T cells from ADU-S100-treated tumors. Normalized enrichment scores (NES), nominal *P* values, and false discovery rates (FDR) are indicated in each panel.

